# Single-cell profiling of five paediatric airway tissues reveals shared and tissue-specific immune programs that evolve from infancy to adolescence

**DOI:** 10.64898/2026.12.20.775650

**Authors:** Gunjan Dixit, Shivanthan Shanthikumar, Liam Gubbels, George Howitt, Louise King, Anson Tsz Chun Wong, Hannah Walker, Casey J.A. Anttila, Ling Ling, Davide Vespasiani, Peter F. Hickey, Daniela Amann-Zalcenstein, Karen Davies, Eric Levi, Sarath C. Ranganathan, Hamish W. King, Jovana Maksimovic, Alicia Oshlack, Melanie R. Neeland

**Author notes:** **Corresponding authors:** Melanie R. Neeland, Murdoch Children’s Research Institute, 50 Flemington Road, Parkville VIC 3052 AUS,; Alicia Oshlack, Peter MacCallum Cancer Centre, 305 Grattan Street, Melbourne, VIC, 3000. Contributed equally (Gunjan Dixit, Shivanthan Shanthikumar). Co-senior authors (Alicia Oshlack, Melanie R. Neeland).

## Abstract

An integrated understanding of how immune and epithelial cell populations are organised and develop across respiratory tissues during childhood is lacking. Existing single-cell reference atlases have largely focused on adult tissues or individual anatomical sites, limiting our understanding of the cellular diversity and developmental changes that characterise the paediatric respiratory tract. Here, we generated earlyAIR, a cross-tissue single-cell atlas comprising 567,408 cells from 120 samples across five respiratory tissues collected from 54 children aged 1–16 years. We found that immune cell composition differed across lymphoid and mucosal compartments, with mucosal tissues enriched for memory, effector and tissue-resident populations, including CXCR3^+^ and activated memory B cells, and CD4 TRM cells with distinct inflammatory transcriptional profiles. Myeloid profiling captured mast cells and neutrophils, populations that are often under-represented in single-cell studies, revealing tissue-specific mast cell distributions and strong interferon-stimulated gene responses in neutrophils. Age-related changes in adaptive immune cell composition included shifts in germinal centre and memory B cell populations, as well as follicular and memory T cell populations, particularly within lymphoid tissues. In parallel, age was associated with coordinated downregulation of interferon-associated programs across immune and epithelial populations, spanning all four major cell lineages and both mucosal and lymphoid tissues, alongside more restricted reductions in TNF/NFκB and other inflammatory pathways, predominantly at mucosal sites. Together, these findings reveal extensive age-associated remodelling of the paediatric respiratory immune system, involving changes in cellular composition, transcriptional maturation and a progressive attenuation of interferon and inflammatory responses across respiratory tissues.

## INTRODUCTION

The respiratory tract is continuously exposed to inhaled particles, environmental pollutants, and microbial pathogens. Immune defence across this extensive mucosal surface is coordinated by specialised epithelium, mucosa-associated lymphoid tissues, and diverse populations of resident and recruited immune cells (Mettelman et al., 2022). Together, these systems maintain tissue homeostasis while enabling rapid and appropriately targeted responses to external challenges. Disruption of these processes contributes to a broad range of infectious and inflammatory respiratory diseases, which collectively represent a major source of morbidity throughout life.

Age is a fundamental determinant of immune function. Across numerous respiratory diseases, children exhibit distinct patterns of susceptibility, clinical presentation, and disease severity compared with adults, indicating important differences in immune system experience (i.e. prior exposure to common pathogens), organisation, and regulation (Smits and Jochems, 2024). Childhood is characterised by profound immunological maturation, during which immune cells acquire tissue-specific and functional identities that shape responses to environmental exposures. Respiratory diseases, such as asthma and respiratory tract infections, are among the leading causes of disease burden during childhood (Zhu et al., 2025). Understanding how immune development is coordinated across the respiratory tract is therefore essential for elucidating disease mechanisms and informing strategies for prevention and treatment.

Single-cell RNA sequencing (scRNA-seq) has transformed our understanding of tissue immunity by enabling high-resolution characterisation of cellular composition and transcriptional states. In the respiratory tract, the Human Lung Cell Atlas has identified previously unrecognised cell populations and disease-associated transcriptional programs shared by multiple diseases (Sikkema et al., 2023). Similarly, studies sampling multiple airway sites within the same individuals have demonstrated anatomical variation, including differences in gene expression within the same epithelial cell types between nasal and lower airway sites (Deprez et al., 2020). Human tonsil atlases have further expanded our understanding of respiratory lymphoid tissues, revealing diverse immune cell populations, differentiation trajectories and transcriptional programmes governing B cell maturation, antibody class switching and immune memory (King et al., 2021; Massoni-Badosa et al., 2024). However, these reference atlases have focused predominantly on adult tissues. Although some studies have included children, most have examined restricted age groups or specific clinical populations, limiting their ability to resolve immune developmental changes across childhood.

Emerging evidence indicates that respiratory immune development involves both changes in cellular composition and age-dependent shifts in cell function. Studies have demonstrated age-associated differences in lung immune and epithelial cell composition, alongside developmental changes in transcriptional programs, including enhanced interferon-associated gene expression in children compared with adults (De Man et al., 2026; Yoshida et al., 2022). Given that the respiratory tract comprises anatomically and functionally distinct compartments exposed to different environmental and microbial pressures, immune maturation is likely to involve both shared developmental programmes and tissue-specific changes. However, we lack an integrated understanding of how epithelial and immune cell composition and transcriptional states develop across upper and lower airway mucosal sites and associated lymphoid tissues during childhood.

Here, we generated a cross-tissue single-cell transcriptomic atlas of the paediatric respiratory tract, spanning upper and lower airway mucosal sites and associated lymphoid tissues. Using this resource, we characterised shared and tissue-specific immune cell populations and phenotypes and investigated age-associated changes in immune cell abundance and gene expression. This study provides a comprehensive framework for understanding the development and organisation of the paediatric respiratory immune system throughout childhood.

## RESULTS

### 1. earlyAIR: Building a comprehensive immune cell atlas of five paediatric airway tissues across childhood

To address the limited representation of children in existing single-cell respiratory reference atlases, we established earlyAIR, a multi-tissue paediatric reference cohort spanning key locations of the upper and lower respiratory tract. Samples were collected from lymphoid tissues (tonsils and adenoids) and mucosal sites (nasal brushings, bronchial brushings and bronchoalveolar lavage [BAL]) and profiled using the 10x Genomics NextGEM Flex v1 platform (Figure 1A). In total, we processed 120 samples from 54 children spanning preschool age (1–5 years, n = 22), childhood (6–10 years, n = 18) and adolescence (11–16 years, n = 14), with ages ranging from 1.09 to 16.27 years (Figure 1B, Supplementary Tables 1-2). Across these samples, we profiled a total of 567,408 high-quality cells from the five tissues (Supplementary Figure 1.1A-B), establishing a comprehensive resource of tissue-specific immune and epithelial cell populations in children.

**Figure 1.**
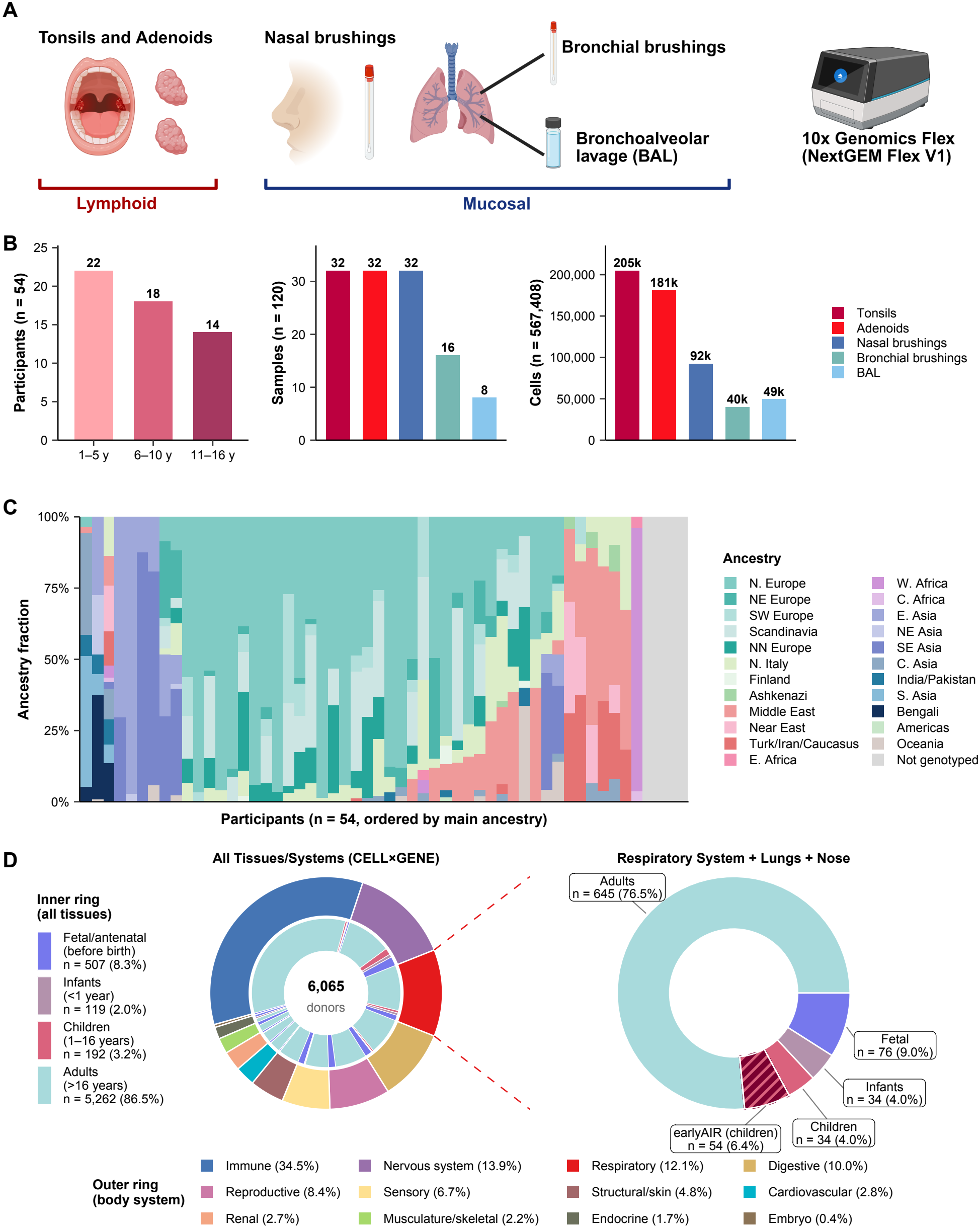
earlyAIR: building a comprehensive immune cell atlas of five paediatric airway tissues across childhood. **(A)** Tonsils, adenoids, nasal brushings, bronchial brushings, and bronchoalveolar lavage (BAL) samples were collected from 54 paediatric participants. Single-cell RNA sequencing was performed on all sample types using 10x Genomics NextGEM Flex v1. **(B)** Summary of cohort composition. Left: age distribution of the 54 participants across three age groups [pre-school aged (1–5 years); early childhood (6–10 years); and adolescence (11–16 years)]. Centre: number of samples collected per tissue type (total n=120 samples), with 32 samples each from tonsils, adenoids, and nasal brushings, 16 samples from bronchial brushings, and 8 samples from BAL. Right: number of cells profiled per tissue type, a total of 567,408 cells contribute towards this atlas. **(C)** Genetically inferred ancestry for each participant (n = 54), estimated by Gencove ancestry deconvolution. Each column represents one participant, ordered by main ancestry component. Grey columns are participants who were not genotyped due to limited sample. **(D)** Graphical representation of the under-representation of paediatric samples in the CELL×GENE database. Left: nested donut chart showing the distribution of healthy donors across all tissue systems in CELL×GENE (outer ring, total n = 6,065 donors, coloured by broad tissue/systems). The inner ring shows the age breakdown per tissue system: fetal/antenatal (n=507, 8.3%), infants (n=119, 2.0%), children 1–16 years (n=192, 3.2%) and adults (n=5,262, 86.5%). The respiratory system component (red, 12.1%) is expanded to the right as a donut chart showing the age breakdown of healthy donors within the respiratory system which includes samples from the lungs and nose (fetal n=76, 9.0%, infants <1 year n=34, 4.0%, children n=34, 4.0%; and adults n=645, 76.5%), with earlyAIR paediatric donors (n=54, 6.4%, striped) overlaid.

To characterise the genetic ancestry of the cohort, we performed ancestry deconvolution using Gencove (Li et al., 2021) in participants with available genotyping data (Figure 1C, Supplementary Table 3). The cohort was predominantly of European ancestry, with contributions from East and Southeast Asian, Middle Eastern, South Asian, African and Oceania ancestry backgrounds (Figure 1C, Supplementary Figure 1.1C). This distribution reflects the diversity of the recruitment population at a metropolitan Australian public paediatric hospital (Australian Bureau of Statistics Census of Population and Housing Report, 2021).

We assessed the representation of paediatric donors in the CELL×GENE database to contextualise the contribution of earlyAIR relative to existing publicly available single cell reference datasets (Figure 1D). Of the 6,065 healthy donors represented in CELL×GENE, the majority were adults (86.5%), with fetal donors accounting for 8.3%, infants for 2.0%, and only 192 (3.2%) being children aged 1–16 years. Paediatric representation was even more limited within respiratory tissue datasets, with just 34 donors (4.3%) aged 1–16 years. The earlyAIR cohort therefore addresses a major gap in publicly available reference resources for healthy paediatric respiratory tissues and provides an important foundation for characterising age-associated changes in cellular composition and gene expression across the respiratory tract.

### 2. Cellular diversity across the paediatric airway

The tissue types collected, cell numbers analysed, age, and sex of each participant in the earlyAIR cohort are summarised in Figure 2A. Ten participants (18.5%) contributed samples from four tissue types, and 33 (61%) contributed samples from at least two tissue types. Tonsils, adenoids, and nasal brushings were the most extensively sampled tissues, with 32 donors each, followed by bronchial brushings (n = 16) and BAL (n=8). Donor and sex distributions across annotated populations are shown in Supplementary Figure 2.1A–D; female participants (25/54 children, representing 44.1% of cells) were represented in all populations.

**Figure 2.**
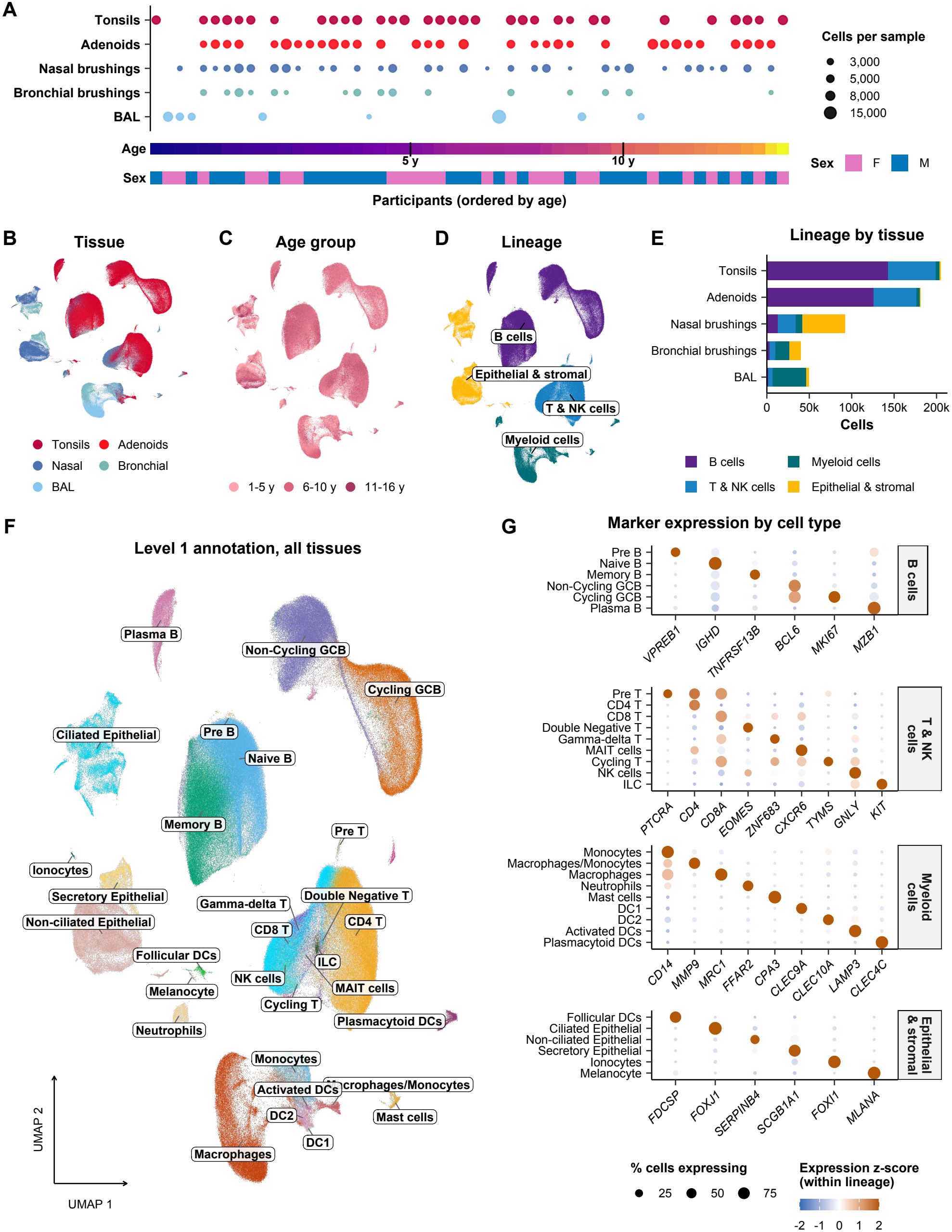
Cellular diversity across the paediatric airway. **(A)** Overview of cell numbers analysed per tissue and donor, ordered by age, with sex indicated as a demographic variable. **(B–D)** UMAP of all cells (n = 567,408), coloured by (B) tissue of origin, (C) age group and (D) major cell lineage. **(E)** Number of cells analysed per major cell lineage in each tissue. **(F)** UMAP of the 30 cell types identified across all tissues at Level 1 annotation (the broadest of three hierarchical annotation levels). GCB, germinal centre B cells; MAIT, mucosal-associated invariant T cells; ILC, innate lymphoid cells; Mφ, macrophages; cDC, conventional dendritic cells; pDCs, plasmacytoid dendritic cells. **(G)** Expression of canonical marker genes per cell type, grouped by lineage. Dot size is the percentage of cells expressing the gene; colour is mean expression z-scored across cell types within each lineage.

Single-cell RNA sequencing data from each tissue containing two batches (tonsils, adenoids, nasal brushings) were integrated using Harmony (Korsunsky et al., 2019) and then merged across all tissues. The resulting embedding primarily reflected biological cell identity, while retaining some expected tissue-specific structure (Figure 2B–E). This was particularly evident in lymphoid tissues, which were enriched for T and B cell populations; brushing samples, which contained greater proportions of epithelial cells; and BAL samples, which were enriched for myeloid lineage cells. These tissue differences in cellular composition were consistent across donors (Supplementary Figure 2.1E). Unsupervised clustering at higher resolution identified 30 transcriptionally distinct cell populations within the four major lineages at Level 1 annotation, the broadest of three hierarchical annotation levels (Figure 2F). Representative marker genes supporting these annotations are shown in Figure 2G, while UMAP visualisations and marker genes for the more granular Level 2 and Level 3 annotations are provided in Supplementary Figure 2.2-2.3.

### 3. Age-associated changes in germinal centre response and enrichment of activated memory B cells at mucosal sites

We recovered 286,501 B cells representing 50.49% of all cells. B cells were resolved into six major subsets at the first level of annotation and 26 subsets at the finest resolution (Figure 3A, Supplementary Figure 3.1-3.2). Naïve B cells comprised the largest population (35.5%), followed by memory B cells (MBC) (23%), non-cycling germinal centre (GC) B cells (21.1%) and cycling GC B cells (15.4%). Naïve B cells resolved into six subsets at Level 3, dominated in every tissue by Naive B_1 cells (52.3–85.0% of naive B cells). Naive B cell subsets expressing interferon genes were the most tissue-restricted (Supplementary Figure 3.1A-B) (Massoni-Badosa et al., 2024). Given differences in B cell composition across tissues, we grouped samples into lymphoid (tonsils and adenoids) and mucosal (nasal and bronchial brushings, and BAL) compartments for downstream analysis (Figure 3B). As expected, GC B cells were enriched in lymphoid tissues, whereas MBCs were more abundant in mucosal tissues (Figure 3C). Notably, despite their lower overall abundance, we identified 2,815 GC B cells in mucosal tissues, encompassing both cycling and non-cycling populations (Figure 3D). The balance of cycling and non-cycling GC B cells was the same in both compartments (Supplementary Figure 3.2B). These cells expressed canonical GC B cell markers, including *BCL6* (Figure 3D), *LMO2*, *MEF2B*, *AICDA*, *CXCR4*, *CXCR5* and *RGS13* (Supplementary Figure 3.2) (Espinoza et al., 2023; Massoni-Badosa et al., 2024). GC B cell abundance declined with age in lymphoid tissues (FDR=3.8e-06), with no significant change in mucosal tissues (FDR=0.18; Figure 3E). These mucosal GC B cells were, however, unevenly distributed across children, with contributions from a small subset of individuals. Among children with detectable GC B cells, 6 of 25 children with nasal GC B cells, 2 of 12 with bronchial brushing GC B cells, and 2 of 5 with BAL GC B cells had at least 50 cells. Furthermore, the two largest contributors accounted for 51.8%, 66.3% and 97.1% of the total GC B cells identified in nasal, bronchial and BAL samples, respectively (Supplementary Figure 3.2D).

**Figure 3.**
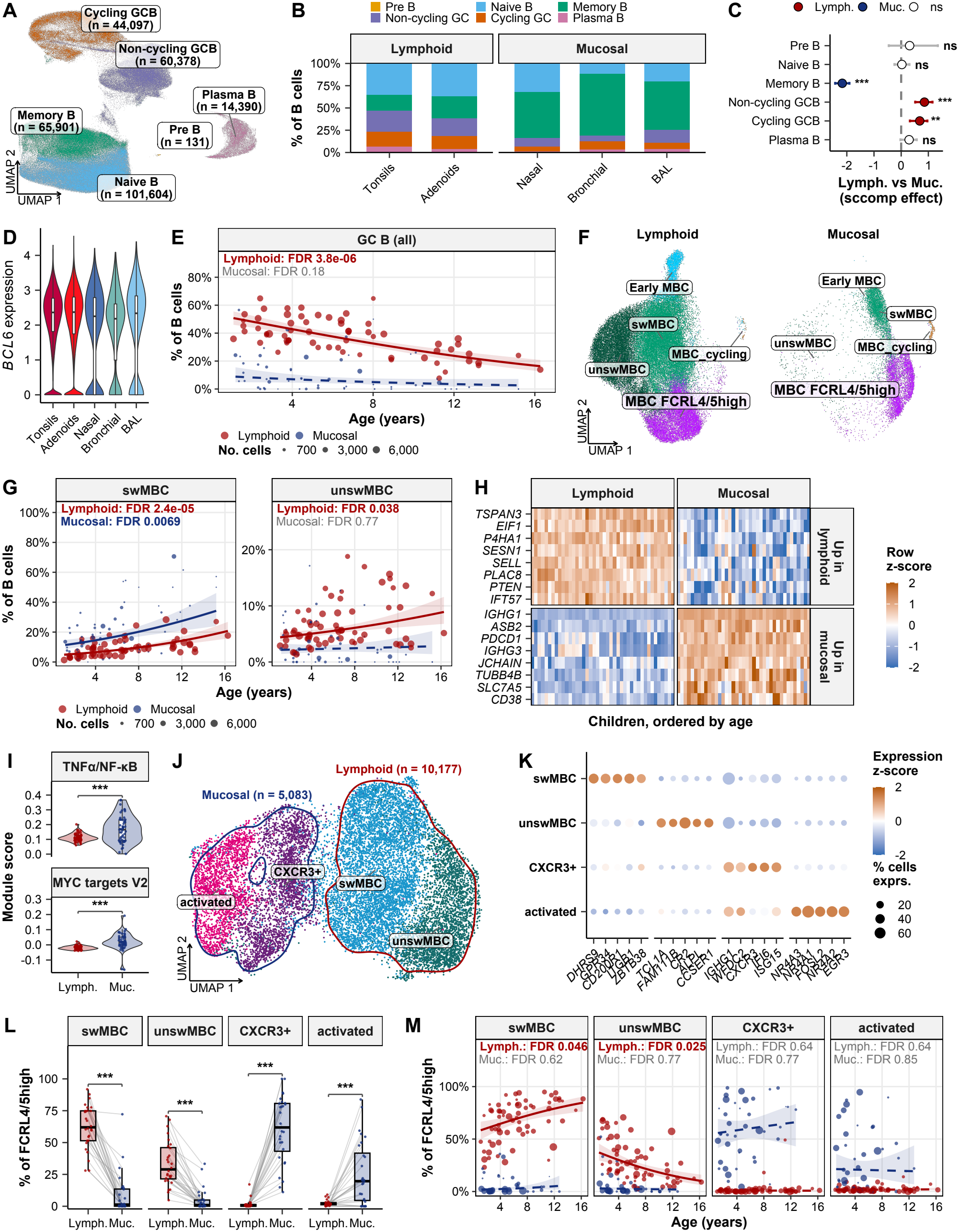
Age-associated changes in germinal centre response and enrichment of activated memory B cells at mucosal sites. **(A)** UMAP of all B lineage cells coloured by Level 1 annotation, with the number of cells in each subset indicated on the plot. **(B)** B lineage composition across tissues, shown as the percentage of B cells belonging to each Level 1 subset. Tissues are grouped by compartment: lymphoid (tonsils, adenoids) and mucosal (nasal brushings, bronchial brushings, BAL). **(C)** Differential abundance of B cell subsets across lymphoid and mucosal compartments. Subsets enriched in lymphoid tissue are shown in red and those enriched in mucosal tissue in blue; open points indicate no significant difference. Significance is indicated by asterisks. **(D)** Expression of BCL6 in germinal centre B (GCB) cells in each tissue. **(E)** Visualisation of age-associated changes in GCB cell proportions across lymphoid and mucosal compartments. Each point represents an individual donor–tissue sample, with point size indicating the number of cells analysed. Lines show the age-associated trends within each compartment; dashed lines, not significant. FDR-adjusted p-values are shown for each compartment**. (F)** UMAP visualisation of memory B cell heterogeneity (annotation level 2) across lymphoid and mucosal compartments, highlighting the FCRL4/5-high memory B-cell subset. **(G)** Visualisation of age-associated changes in switched (swMBC) and unswitched (unswMBC) memory B cell proportions across lymphoid and mucosal compartments, as per part E. **(H)** Heatmap of differentially expressed genes (DEGs) between lymphoid and mucosal compartments within the FCRL4/5high memory B cell population. The top 8 genes enriched in each compartment with a greater than 1.5-fold difference are shown. **(I)** Module scores for two MsigDB Hallmark gene sets (“TNFα signalling via NF-κB” and “MYC targets V2”) in FCRL4/5high memory B cells, averaged per donor × tissue sample. **(J)** Four FCRL4/5-high memory B-cell subclusters identified by clustering and visualised by UMAP, with each subcluster shown in a distinct colour. **(K)** Marker gene expression distinguishing the four FCRL4/5-high memory B-cell subclusters. **(L)** Abundance of the four FCRL4/5-high memory B-cell subclusters across lymphoid and mucosal compartments. Each point represents a donor, with paired samples connected by grey lines. **(M)** Visualisation of age-associated changes in the four FCRL4/5-high memory B cell subclusters across lymphoid and mucosal compartments, as per parts E and G.

Given the differences in MBC abundance between tissues, we next performed subclustering to characterise their heterogeneity, identifying five populations: early MBCs, switched MBCs (swMBCs), unswitched MBCs (unswMBCs), cycling MBCs and an FCRL4/5^high^ population (MBC_FCRL4/5^high^) (Carrasco et al., 2021) (Figure 3F). The proportion of swMBCs increased with age in both lymphoid (FDR=2.4e-05) and mucosal tissues (FDR=0.0069), whereas unswMBCs increased modestly with age in lymphoid tissues only (lymphoid: FDR=0.038; mucosal: FDR=0.77) (Figure 3G), consistent with the progressive accumulation of memory B cells during childhood.

The MBC_FCRL4/5^high^ population showed additional tissue-associated heterogeneity, with 217 genes differing more than 1.5-fold between lymphoid and mucosal compartments (127 higher in mucosal and 90 higher in lymphoid cells; FDR < 0.05; Figure 3H). Mucosal MBC_FCRL4/5^high^ cells showed statistically significant enrichment of inflammatory and proliferative programs, including TNFα/NF-κB signalling and MYC targets V2 (Figure 3I). Further subclustering resolved this population into four phenotypes: swMBC, unswMBC, CXCR3+ and activated MBCs (Figure 3J-K). Their distribution differed markedly by tissue, with swMBC and unswMBC phenotypes predominating in lymphoid tissues, whereas CXCR3+ and activated phenotypes were enriched in mucosal tissues (all p<0.001; Figure 3L). Within this population, the swMBC phenotype increased with age in lymphoid tissues (FDR=0.046) and the unswMBC phenotype decreased (FDR=0.025), whereas the mucosal-enriched CXCR3+ and activated populations remained relatively stable with age (Figure 3M), potentially reflecting the maintenance of specialised mucosal memory populations throughout childhood.

### 4. Mucosal enrichment of activated memory T cells and age-associated remodelling of follicular T cells

We recovered 140,049 T/NK cells, which were resolved into 24 subsets at the finest level of annotation (Level 3) (Figure 4A, Supplementary Figure 4.1). The most abundant populations were CD4 T follicular helper cells (CD4 TFH; 14.8%), CD4 naïve T cells (CD4 TN; 13.0%), CD8 effector/memory T cells (CD8 TE/M; 11.3%), CD4 central memory T cells (CD4 TCM; 10.3%) and CD8 naïve T cells (CD8 TN; 7.5%). As observed for B cells, T/NK cell composition differed substantially between tissues, with lymphoid and mucosal compartments providing the most biologically relevant distinction for subsequent analyses (Figure 4B).

**Figure 4.**
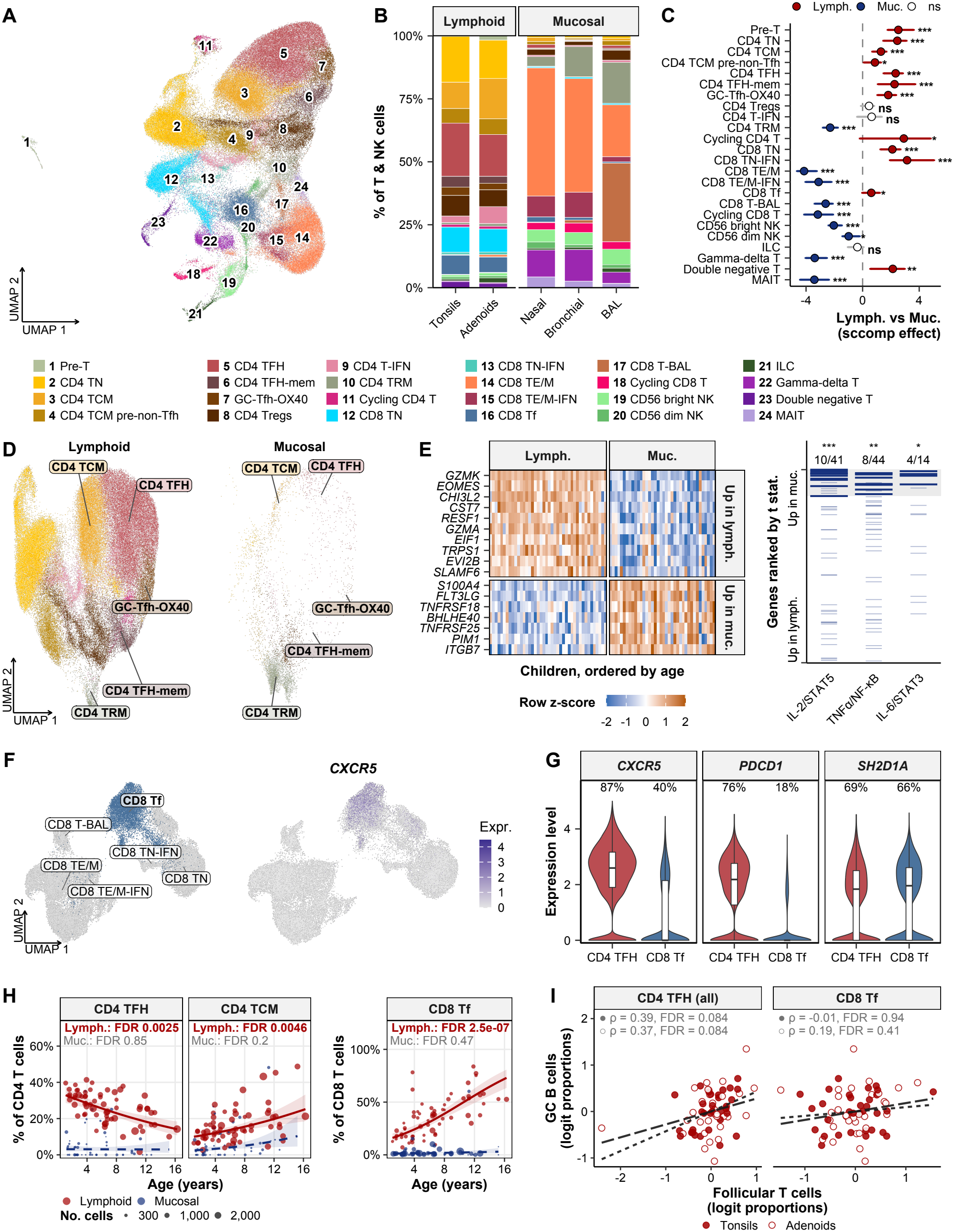
Mucosal enrichment of activated memory T cells and age-associated remodelling of follicular T cells. **(A)** UMAP of all T & NK lineage cells coloured by Level 3 annotation, with each subset numbered as in the key. **(B)** T & NK lineage composition across tissues, shown as the percentage of T & NK cells belonging to each Level 3 subset. Tissues are grouped by compartment: lymphoid (tonsils, adenoids) and mucosal (nasal brushings, bronchial brushings, BAL). **(C)** Differential abundance of T & NK cell subsets across lymphoid and mucosal compartments. Subsets enriched in lymphoid tissue are shown in red and those enriched in mucosal tissue in blue; open points indicate no significant difference. Significance is indicated by asterisks. **(D)** UMAP visualisation of CD4 T cell heterogeneity (annotation level 3) across lymphoid and mucosal compartments, with specific populations highlighted. **(E)** (Left) Heatmap of differentially expressed genes (DEGs) between lymphoid and mucosal compartments within the CD4 TRM population. Genes with a greater than 2-fold difference are shown. (Right) Hallmark gene sets over-represented among genes higher in mucosal CD4 TRM cells (FDR < 0.05). All tested genes are ranked by moderated t statistic, from up in lymphoid (bottom) to up in mucosal (top). Each column shows the tested members of one set: long ticks are DEGs and short faint ticks are other set members. The grey band spans the ranks of the DEGs. **(F)** UMAP of total CD8 T cells with CD8 Tf cells highlighted in blue (left) and expression of TFH-gene CXCR5 in purple (right). **(G)** Expression of canonical TFH markers in CD4 TFH (red) and CD8 Tf (blue) cells. Percentages are the fraction of cells with detected expression. **(H)** Visualisation of age-associated changes in CD4 TFH and CD4 TCM (% of CD4 T cells) and CD8 Tf (% of CD8 T cells) proportions across lymphoid and mucosal compartments. **(I)** CD4 follicular T (CD4 TFH + CD4 TFH-mem + GC-Tfh-OX40) and CD8 Tf, as percentage of T & NK cells, against germinal centre B (cycling + non-cycling GCB, % of B cells) in tonsils (filled) and adenoids (open). Partial Spearman ρ (adjusted for age and batch) and FDR across the four tests are shown per tissue (● tonsils, ○ adenoids). Solid lines, FDR < 0.05; dashed lines, FDR ≥ 0.05.

This comparison revealed marked differences across the majority of populations, with lymphoid tissues enriched for naïve T cells, CD4 TFH cells and double-negative T cells, whereas mucosal tissues showed greater proportions of tissue-resident memory (TRM), effector and activated T cells, alongside unconventional T-cell populations, including γδ T cells and MAIT cells (Figure 4C). These differences were particularly evident within the CD4 T cell compartment (Figure 4D), where differential gene expression analysis identified 92 genes differing more than 1.5-fold in CD4 TRM cells between lymphoid and mucosal tissues (FDR < 0.05), of which 17 differed more than 2-fold (Figure 4E). Specifically, CD4 TRM cells showed higher expression of genes including *GZMK*, *GZMA*, *EOMES* and *CST7* in lymphoid tissues, whereas mucosal CD4 TRM cells showed higher expression of *S100A4*, *TNFRSF18*, *TNFRSF25*, *BHLHE40*, *PIM1* and *ITGB7* (Figure 4E, left). Genes significantly higher in mucosal CD4 TRM cells were over-represented in the Hallmark IL-2/STAT5 signalling (FDR = 1 × 10), TNFα/NF-κB signalling (FDR = 0.006) and IL-6/JAK/STAT3 signalling (FDR = 0.02) gene sets (Figure 4E, right).

Within the CD8 T cell compartment, we identified a population expressing *CXCR5*, *PDCD1* and *SH2D1A*, consistent with a follicular CD8 T cell phenotype (CD8 Tf) (Figure 4F). These cells have recently been characterised in human lymphoid tissues, including tonsils, where they exhibit features of tissue-resident memory cells, have cytotoxic properties, and antiviral activity (Rivera Ballesteros et al., 2026; Yu and Ye, 2018). We therefore further investigated the relationship between these cells and conventional CD4 TFH cells (Figure 4G). CD4 TFH cell abundance declined with age in lymphoid tissues (FDR=0.0025), whereas CD4 TCM (FDR=0.0046) and CD8 Tf cells (FDR=2.5e-07) increased with age (Figure 4H). Neither population showed significant age-associated differences in mucosal tissues, where both were considerably less abundant. Additional age-associated changes across lymphoid tissues were also observed, including increases in CD4 TCM pre-non-Tfh and Tregs, and decreases in cycling CD4 T cells and pre-T cells (Supplementary Figure 4.1D–E).

Given the specialised role of follicular T cells in the germinal centre microenvironment, we next examined whether the abundance of CD4 TFH cells and CD8 Tf cells was associated with GC B cell abundance within the same individuals (Figure 4I). Follicular T cells provide essential signals that support GC B cell survival, selection, proliferation and differentiation into memory B cells and antibody-secreting cells (Betzler et al., 2023). In lymphoid tissues, both GC B cells (FDR = 3.8 × 10□□) and CD4 TFH cells (FDR = 0.0025) decreased in abundance with age, whereas CD8 TF cells increased (FDR = 2.5 × 10□□). This appeared linked to broader adaptive immune responses, as CD4 follicular T-cell abundance showed a positive association with GC B-cell abundance in both tonsils (ρ = 0.39, p = 0.033) and adenoids (ρ = 0.37, p = 0.042), although these associations did not remain significant after correction for multiple testing (FDR = 0.084). In contrast, CD8 TF-cell abundance was not associated with GC B-cell abundance after adjustment for age and batch (tonsils ρ = −0.01; adenoids ρ = 0.19; FDR ≥ 0.41) (Figure 4I).

### 5. Dynamic inflammatory mast cell and neutrophil states throughout airway tissues

We recovered 72,297 myeloid cells, with cell annotation revealing 14 cell subsets (Figure 5A; Supplementary Figure 2.3C). Macrophages made up most of the compartment (66.9% of myeloid cells), and alveolar macrophages alone accounted for 49.8%. Monocytes and dendritic cells together made up a further 25.6%. In contrast to the B cell and T/NK compartments, which differed compositionally between lymphoid and mucosal sites, myeloid composition varied substantially among the three mucosal sites (Figure 5B). Monocytes were the largest population in nasal brushings (43.9% of myeloid cells), whereas alveolar macrophages dominated bronchial brushings (39.0%) and BAL (74.4%), and were almost absent from the upper airway (≤0.1%). In the lymphoid tissues, SELENOP macrophages were the largest population in tonsils (38.9%), and plasmacytoid dendritic cells in adenoids (34.1%). The restriction of alveolar macrophages to the lower airway is consistent with their identity as a lung-resident population (Sikkema et al., 2023; Travaglini et al., 2020). The prominence of monocytes in nasal brushings also agrees with single-cell profiling of the paediatric nasal mucosa (Yoshida et al., 2022). The dataset also captured two populations that are rarely recovered by single-cell RNA-seq: mast cells (2.7% of myeloid cells) and neutrophils (4.7%).

**Figure 5.**
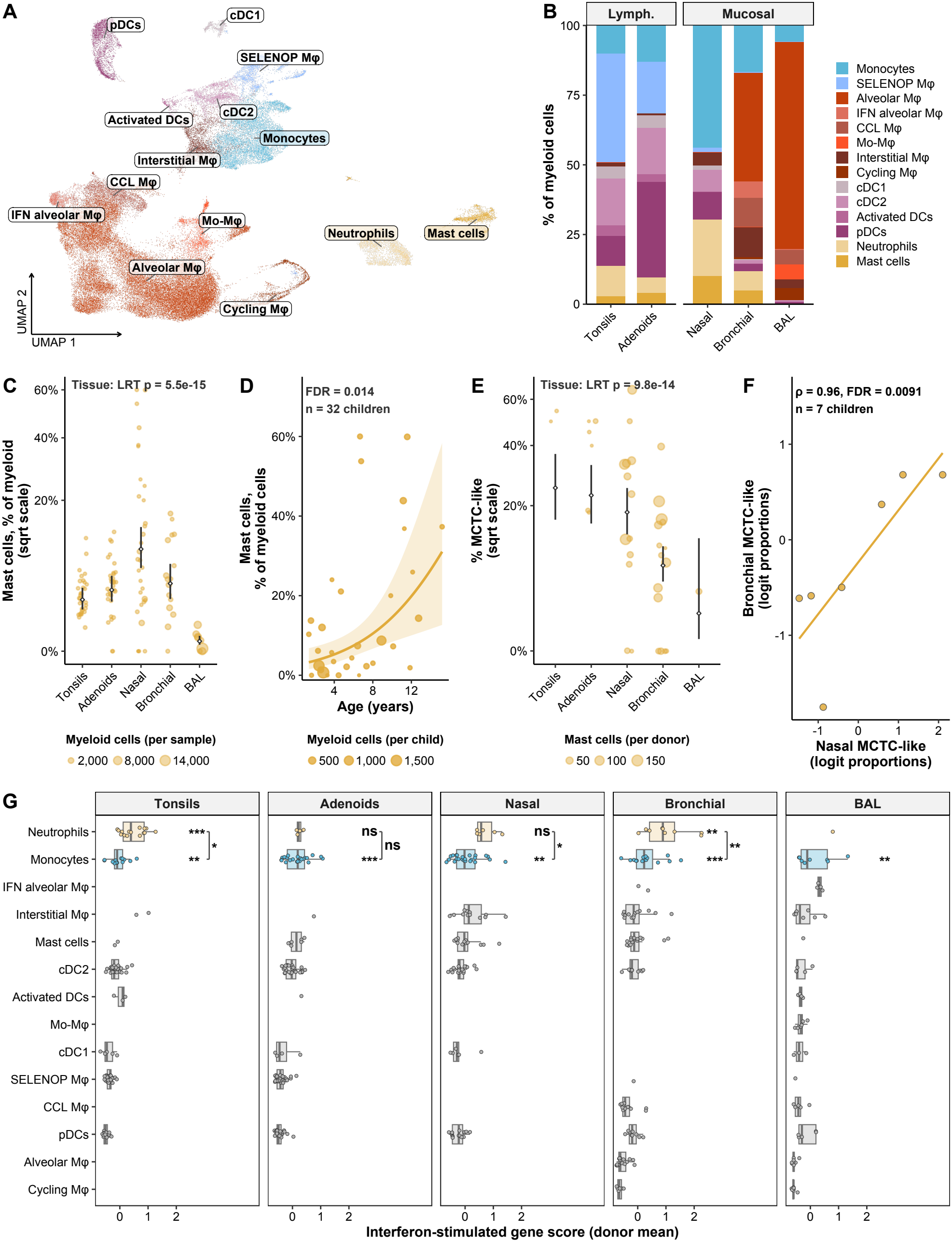
Dynamic inflammatory mast cell and neutrophil states throughout airway tissues. **(A)** UMAP of all myeloid lineage cells (n = 72,297) coloured by Level 2 annotation, with mast cells, neutrophils and monocytes highlighted. Mφ, macrophages; cDC, conventional dendritic cells; pDCs, plasmacytoid dendritic cells. **(B)** Myeloid lineage composition across tissues, shown as the percentage of myeloid cells belonging to each Level 2 subset. Tissues are grouped by compartment: lymphoid (tonsils, adenoids) and mucosal (nasal brushings, bronchial brushings, BAL). **(C)** Mast cell abundance across tissues, shown as the percentage of myeloid cells. Each point represents an individual donor–tissue sample, with point size indicating the number of myeloid cells analysed. Diamonds and bars show the model estimate and 95% confidence interval; the p-value is for the tissue effect. **(D)** Visualisation of age-associated changes in mast cell proportions in nasal brushings. Each point represents an individual child, with point size indicating the number of myeloid cells analysed. The line and band show the age-associated trend and 95% confidence interval, with the FDR-adjusted p-value shown. **(E)** Proportion of MC_TC-like (chymase-positive) mast cells across tissues, shown as the percentage of mast cells. Each point represents an individual donor–tissue sample, with point size indicating the number of mast cells analysed. Diamonds, bars and p-value as in C. **(F)** Proportion of MC_TC-like mast cells in paired nasal and bronchial brushings from the same children. Each point represents an individual child. Partial Spearman ρ, adjusted for age and batch, and FDR; solid line, FDR < 0.05. **(G)** Interferon-stimulated gene (ISG) module score by myeloid subset and tissue. Each point represents a donor mean, with boxplots shown where at least three donors contribute. Significance is indicated by asterisks: neutrophils or monocytes against the rest of the myeloid compartment (beside each row), and neutrophils against monocytes (bracket).

Mast cells made up a larger share of myeloid cells particularly in nasal brushings (Figure 5C). Modelling the proportion of mast cells among myeloid cells in each sample, while accounting for multiple samples from the same child, showed that tissue had a strong effect on mast cell abundance (likelihood-ratio test, p = 5.5 × 10□¹□). Compared with nasal brushings (an estimated 9.2% of myeloid cells), mast cells were less abundant in tonsils (2.3%; p = 6.9 × 10□□), adenoids (3.3%; p = 0.0012), bronchial brushings (4.0%; p = 0.015) and BAL (0.09%; p < 2 × 10□¹□). In nasal brushings, mast cell abundance also increased with age (FDR = 0.012 0.014, n = 32 children; Figure 5D).

Human mast cells are classically divided into tryptase-only (MC_T) and tryptase–chymase (MC_TC) subtypes (Irani et al., 1986). We classed mast cells as MC_TC-like if they expressed a chymase gene (*CMA1* or *CTSG*). The proportion of MC_TC-like mast cells also differed between tissues (likelihood-ratio test, p = 9.8 × 10□¹□; Figure 5E; Supplementary Figure 5.1B). In the lung, MC_T cells predominate in the bronchi, bronchioles and alveolar parenchyma (Andersson et al., 2009) and make up approximately 97% of mast cells within the bronchial epithelium (Irani et al., 1986), so scarcity of MC_TC-like cells in bronchial brushings is consistent with sampling of an epithelium-associated, MC_T-dominated population in the lower airway. In children with paired nasal and bronchial brushings samples, the proportion of MC_TC-like mast cells was strongly correlated between the two sites (ρ = 0.96, FDR = 0.0091; Figure 5F), whereas total mast cell abundance was not (Supplementary Figure 5.1C).

Neutrophils have proven particularly technically difficult to profile by single-cell RNA-seq and are under-represented in most published datasets (Wigerblad et al., 2022). We found recovery of these cells highly uneven across donors (Supplementary Figure 5.1A). Given that human neutrophils can exhibit stronger interferon-stimulated gene (ISG) responses than monocytes following interferon exposure (Montaldo et al., 2022), we investigated whether this response was also evident across paediatric respiratory tissues and whether neutrophils represented the dominant interferon-responsive myeloid population. We scored all myeloid cells for six canonical ISGs (*IRF1*, *GBP1*, *IFITM2*, *ISG15*, *IFIT3* and *IFITM3*), calculating average scores within each child to minimise the influence of differences in cell recovery between donors. Across all tissues, neutrophils consistently exhibited the highest ISG scores wherever detected, followed by monocytes, while all other myeloid populations showed comparatively lower scores (Figure 5G; Supplementary Figure 5.1D). These findings identify neutrophils as the dominant ISG-expressing myeloid population across paediatric respiratory tissues, highlighting the importance of improving their representation in future single-cell studies.

### 6. Age-related adaptation of mucosal epithelial cells in the airway

Our previous analyses investigated how immune cell composition varies between different airway tissues, and in some cases, how this changes with age. This did not resolve whether there are differences in the functional properties or potential of immune cell states that change throughout childhood. We therefore examined age-associated differential gene expression across cell populations and tissues (Figure 6A). This comparison revealed distinct patterns across lymphoid and mucosal tissues. In lymphoid tissues, several populations showed substantial changes in abundance across age accompanied by relatively few transcriptional changes, including cycling GC B cells, cycling CD4 T cells, and CD8 Tf cells. Conversely, several B cell populations showed marked gene expression changes with age despite relatively stable abundance, particularly plasma cells and naïve B cells in both tonsils and adenoids. Although some genes changed with age in the same direction across multiple B cell populations (Supplementary Figure 6.1A), plasma cells showed the most extensive age-associated transcriptional changes of any lymphoid population, with 394 DEGs in adenoids and 65 in tonsils despite stable cell abundance (Supplementary Figure 6.1B). These changes were also evident when tissues were modelled together, identifying 634 age-associated DEGs (Supplementary Figure 6.1C–E), suggesting progressive transcriptional maturation of the plasma cell compartment throughout childhood. These findings suggest that age-related immune development within lymphoid tissues involves both cell composition changes and transcriptional remodelling.

**Figure 6.**
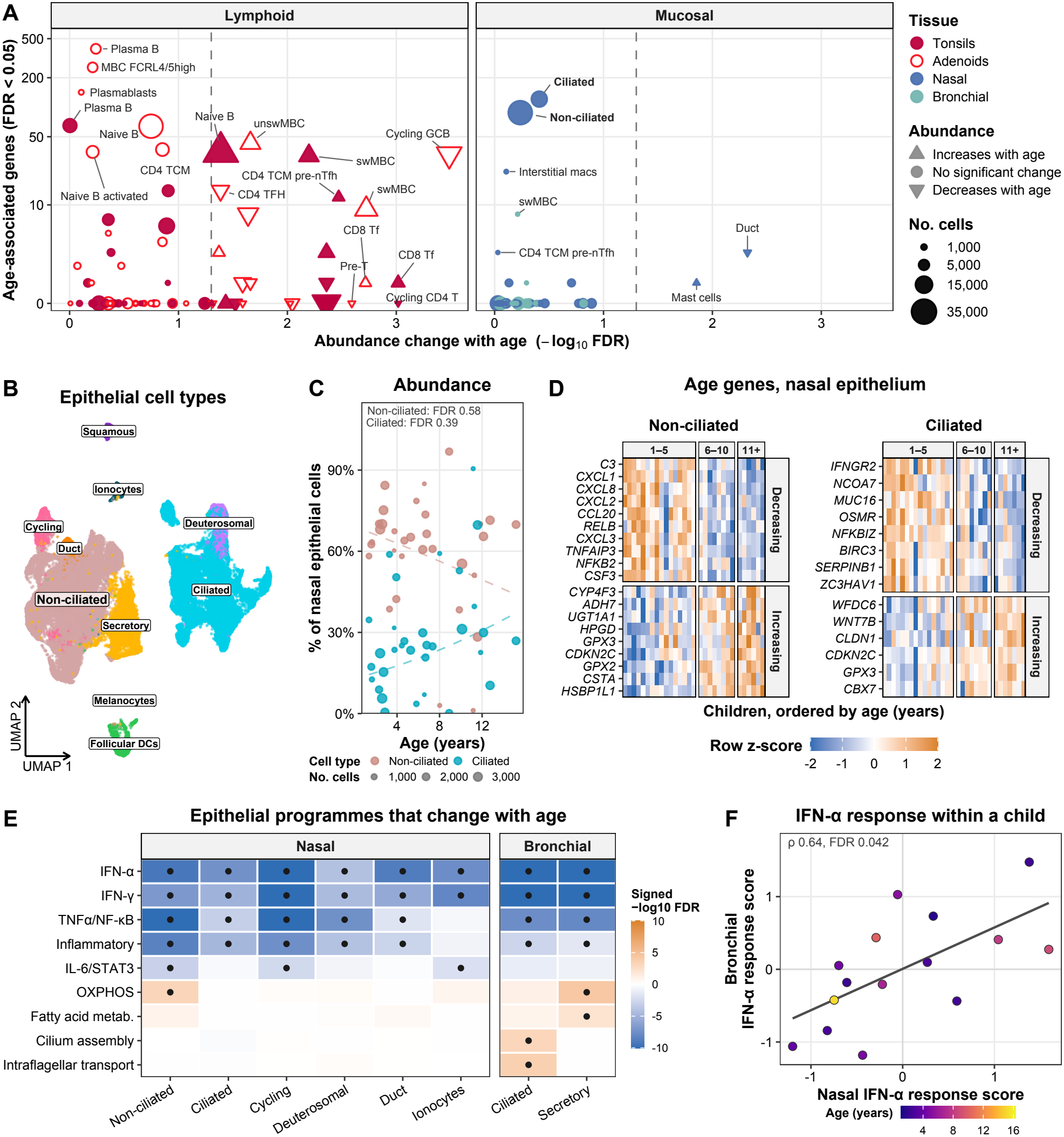
Age-related adaptation of mucosal epithelial cells in the airway. **(A)** Plot showing the relationship between age-associated changes in cell abundance (x-axis) and the number of age-associated differentially expressed genes (DEGs; y-axis) for each cell type, stratified by lymphoid and mucosal tissues. Colours indicate tissue type, triangle orientation indicates the direction of change in abundance with age, and point size represents the number of cells analysed. Filled and open red points, tonsils and adenoids; circles, no significant change in abundance; dashed line, FDR = 0.05. **(B)** UMAP of epithelial lineage cells, coloured according to level 2 annotations. **(C)** Non-ciliated and ciliated cells as a percentage of nasal epithelial cells against age, one point per child (point size, epithelial cells); dashed lines, not significant (FDR ≥ 0.05). **(D)** Selected age-associated genes in nasal non-ciliated and ciliated cells, grouped as decreasing or increasing with age; children ordered by age (1–5, 6–10 and 11+ years). **(E)** Age-associated changes in selected gene-set programs in nasal and bronchial epithelial populations. Colour, signed −log10 FDR (blue, lower in older children; orange, higher); dot, FDR < 0.05. **(F)** IFN-α response scores in paired nasal and bronchial brushings from the same children (mean over each child’s populations in each tissue), coloured by age. Each point represents an individual child. Partial Spearman ρ (adjusted for age and batch) and FDR (over the six tissue pairs; the other five in Supplementary Figure 6.1D); solid line, FDR < 0.05.

Mucosal tissues showed relatively few age-associated changes in cell abundance. However, both ciliated and non-ciliated epithelial populations in nasal brushings exhibited substantial differential gene expression with age despite stable cell proportions (Figure 6A). We recovered 68,561 epithelial and stromal cells, predominantly non-ciliated (47.2%) and ciliated (31.9%) epithelial cells, followed by secretory epithelial cells (9.4%) (Figure 6B; Supplementary Figure 6.2A). Cell composition varied across tissues: nasal brushings were enriched for non-ciliated (63.6%) and ciliated (25.1%) epithelial cells, whereas bronchial brushings and BAL were enriched for ciliated (55.7% and 53.1%) and secretory (39.3% and 37.2%) epithelial cells. Consistent with the overall stability of mucosal cell composition, we observed no significant age-associated changes in ciliated or non-ciliated epithelial cell abundance in nasal samples (Figure 6C), despite substantial age-associated transcriptional changes (Figure 6D). In non-ciliated epithelial cells, genes decreasing with age included several inflammatory chemokines (*CXCL1, CXCL2, CXCL3 and CXCL8*), the cytokine *CSF3*, and inflammatory regulators *TNFAIP3* and *NFKB2*. In ciliated cells, declining genes included *IFNGR2, NFKBIZ* and *BIRC3*. Both populations also showed increased expression of shared genes, including *GPX3* and *CDKN2C* (Supplementary Figure 6.2B).

Gene set testing revealed widespread downregulation of type I and type II interferon, TNF and inflammatory response pathways across several epithelial subsets in both nasal and bronchial samples (Figure 6E). To assess whether these programs were coordinated across mucosal sites within a child, we calculated per-child IFN-α response scores in each tissue (averaged across cell populations) and compared them between nasal and bronchial samples from the same individuals. IFN-α response scores were positively correlated between tissues (ρ = 0.63, FDR = 0.031; Figure 6F), suggesting that a child’s interferon state is shared across the upper and lower airways. IFN-α response scores were also significantly correlated between nasal brushings and both tonsils and adenoids, and between tonsils and adenoids (ρ = 0.57–0.62, FDR ≤ 0.025) (Supplementary Figure 6.2D).

### 7. Coordinated age-related reduction in interferon and inflammatory responses across airway tissues and cell lineages

We next investigated whether the age-associated downregulation of IFN-α pathways observed in epithelial populations in nasal and bronchial samples extended across other tissues and immune cell lineages. We found this pattern was widespread, with downregulation identified in 39 cell populations tested, spanning four tissues (nasal brushings, bronchial brushings, tonsils and adenoids) and all four lineages (B cells, T/NK cells, myeloid cells and epithelial/stromal cells) (Figure 7A, Supplementary Figure 7.1A). Calculation of IFN-α response scores at the individual donor level further demonstrated that this pattern was broadly consistent across children and across immune and epithelial cell lineages, rather than being driven by a subset of individuals (Figure 7B; Supplementary Figure 6.1C). In contrast, analysis of BAL samples showed an opposing trend, with per-child IFN-α response scores increasing with age (ρ = 0.71, p = 0.047; Supplementary Figure 7.1B–C). However, BAL samples were available from only eight children aged 1–10 years, suggesting these findings should be interpreted cautiously.

**Figure 7.**
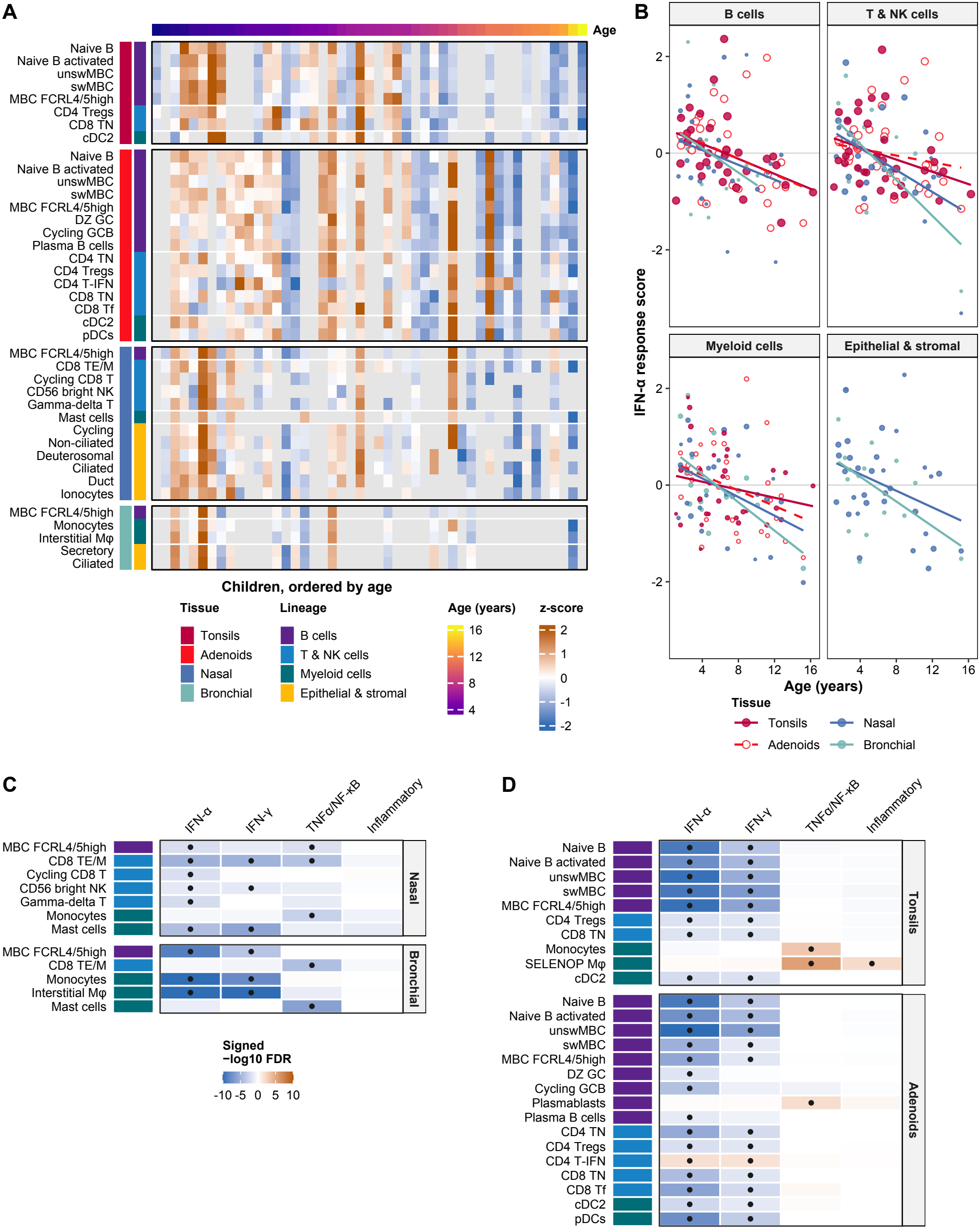
Coordinated age-related reduction in interferon and inflammatory responses across airway tissues and cell lineages. **(A)** IFN-α response score by population (rows) and child (columns, ordered by age; grey, not sampled) for the 40 populations whose IFN-α response changes with age, grouped by tissue and lineage. **(B)** IFN-α response score per child by lineage and tissue, with fitted trends (point size, number of populations). **(C–D)** Age-associated changes in four programs (IFN-α response, IFN-γ response, TNFα signalling via NF-κB and inflammatory response) in the immune populations of (C) nasal and bronchial brushings and (D) tonsils and adenoids. Colour, signed −log10 FDR (blue, lower in older children; orange, higher); dot, FDR < 0.05.

Beyond IFN-α, age-associated attenuation extended to other inflammatory programs. IFN-γ response genes were downregulated with age in 33 populations, spanning all four tissues and all four lineages (Figure 7C-D; Supplementary Figure 7.1A). TNFα/NF-κB signalling was also downregulated in 12 populations, exclusively within nasal and bronchial brushings and across epithelial, myeloid, T/NK and B-cell populations (Figure 7C; Supplementary Figure 7.1A). Similarly, inflammatory response genes declined exclusively in nasal and bronchial epithelial cells (7 populations; Figure 6E; Supplementary Figure 7.1A). IL-6/JAK/STAT3 signalling declined in 5 populations, in adenoid B cells and nasal epithelial cells (Supplementary Figure 7.1A). In contrast, age-associated increases in inflammatory signalling were limited to a small number of lymphoid tissue populations, where TNFα/NF-κB signalling increased in tonsil monocytes, SELENOP macrophages and adenoid plasmablasts (Figure 7D; Supplementary Figure 7.1A). Beyond these inflammatory programs, relatively few pathways were upregulated with age. Oxidative phosphorylation was among the most consistent, increasing in nasal non-ciliated and bronchial secretory epithelial cells, as well as bronchial interstitial macrophages (Supplementary Figure 7.1A).

Collectively, these findings reveal broad age-associated attenuation of interferon responses across airway mucosal and lymphoid tissues, accompanied by more restricted declines in inflammatory signalling, predominantly at mucosal surfaces. Together, these patterns suggest progressive immune remodelling towards a less inflammatory state during childhood and adolescence.

## DISCUSSION

In this study, we generated a comprehensive single-cell reference atlas of five paediatric respiratory tissues (earlyAIR) to provide a comprehensive characterisation of immune and epithelial cell composition and transcriptional states across childhood. By profiling tonsils, adenoids, nasal brushings, bronchial brushings and BAL from 54 children aged 1–16 years, we identified distinct patterns of immune organisation across anatomical compartments (lymphoid vs mucosal, upper vs lower airway), alongside age-associated changes in cell abundance and gene expression. Specifically, we observed enrichment of distinct memory immune cell populations in mucosal tissues, tissue-specific specialisation of myeloid populations across the respiratory tract, and widespread age-associated remodelling of interferon and inflammatory signalling pathways. While previous studies have established anatomical variation in airway cellular composition, comprehensive paediatric reference datasets integrating multiple respiratory sites with age-resolved single-cell profiling remain limited. Our findings highlight the importance of considering both anatomical location and developmental stage when characterising the healthy paediatric airway. By addressing these gaps, earlyAIR provides an important reference dataset for understanding normal airway immune development and identifying immune dysregulation in childhood respiratory disease.

We observed distinct organisation of lymphocyte populations between lymphoid tissues (tonsils, adenoids) and mucosal sites (nasal, bronchial, BAL samples). Tonsils and adenoids were enriched for naïve T cells, GC B cells and CD4-and CD8-TFH cells, reflecting their specialised role in generation of adaptive immune responses. In contrast, mucosal tissues contained greater proportions of memory B cells and tissue-resident memory T cells, alongside activated and unconventional T-cell populations. Notably, we identified GC B cells in mucosal tissues, expressing canonical GC-associated markers. Although less abundant than in lymphoid tissues, their presence is consistent with previous studies identifying GC B cells in human nasal samples (Chorvinsky et al., 2025; Ramirez et al., 2024), suggesting the potential for local GC-like B-cell responses at mucosal sites. The differences between lymphoid and mucosal compartments extended beyond cell composition to the transcriptional states of memory B and T cells. Mucosal FCRL4/5-high memory B cells and CD4 TRM cells showing enrichment of inflammatory and proliferative signalling programs, including TNFα/NF-κB, MYC and IL-2/STAT5 pathways. Together, these findings suggest that memory lymphocytes at mucosal surfaces occupy distinct activation and functional states compared with their counterparts in lymphoid tissues, consistent with a specialised mucosal immune environment supporting local immune surveillance and rapid responses to environmental and microbial exposure (Cheon et al., 2023; Rahimi et al., 2022).

Interestingly, these compartmental differences were not uniform across cell lineages. While the lymphoid versus mucosal grouping provided a biologically meaningful distinction for B and T cells, myeloid and epithelial populations showed greater tissue-specific variation, particularly across the upper and lower airway mucosal sites. As expected, BAL was enriched for alveolar macrophages, while brushing samples were predominantly epithelial, with distinct epithelial compositions between nasal and bronchial sites. These findings are consistent with previous human airway and lung atlases demonstrating anatomical variation in cellular composition along the respiratory tract (Deprez et al., 2020; Sikkema et al., 2023; Travaglini et al., 2020). Mast cell and neutrophil abundance and transcriptional profiles also varied across tissues. Notably, neutrophils exhibited the strongest ISG responses of all myeloid populations across tissues, providing new insight into their functional state, which has been difficult to characterise in previous single-cell studies due to challenges in capturing these cells. Importantly, the availability of paired samples from the same children allowed us to investigate whether immune responses were shared across airway compartments despite these differences in cellular composition. IFN-α response scores were positively correlated between paired nasal and bronchial samples, as well as between nasal brushings and lymphoid tissues, and between tonsils and adenoids, suggesting that interferon responses are coordinated across mucosal and lymphoid compartments within individuals. These findings extend our previous flow cytometry-based analysis of the earlyAIR cohort, which demonstrated correlations in immune cell proportions between paired nasal and bronchial samples, and paired tonsil and adenoid samples (Shanthikumar et al., 2025). Previous studies have also demonstrated concordance in nasal and bronchial epithelial gene expression (Poole et al., 2014). Together, these observations support the potential of nasal sampling as a minimally invasive approach to investigate aspects of lower airway biology in children, which is particularly valuable given the practical and ethical challenges associated with obtaining lower airway samples in paediatric populations.

A further important finding was the extent of age-associated remodelling, involving changes in cell composition. Switched memory B cells increased with age in both lymphoid and mucosal tissues, alongside a shift towards switched phenotypes within FCRL4/5^high^ memory B cells. In lymphoid tissues, CD4 TCM and CD8 Tf cells increased, while naïve CD8 T cells, GC B cells and CD4 TFH cells declined. Notably, associations between follicular T-cell and GC B cell abundance were weak after adjusting for age, suggesting these changes largely reflect independent developmental trajectories. These findings are consistent with previous studies describing age-associated maturation of B cell subsets and accumulation of tissue-resident memory T cells in paediatric mucosal tissues (Connors et al., 2023; Duchamp et al., 2014; Shanthikumar et al., 2025).

Age-associated maturation also extended beyond changes in cell abundance to widespread transcriptional remodelling. The most consistent finding across multiple populations was the downregulation of interferon response programs, with IFN-α response genes decreasing with age in 39 cell populations spanning four tissues and all four major cell lineages. Similarly, IFN-γ response genes were downregulated in 33 cell populations across multiple lineages, while TNFα/NF-κB signalling and inflammatory response programs also declined across multiple populations, predominantly within nasal and bronchial mucosal tissues. Notably, these transcriptional changes occurred despite relatively limited age-associated changes in cell abundance, suggesting that developmental remodelling at mucosal surfaces may be more readily captured through transcriptional profiling than through changes in the relative abundance of immune and epithelial populations. Collectively, these findings point to a broad attenuation of baseline interferon and inflammatory activity during childhood, consistent with previous studies reporting higher basal interferon-response activity in the airways of children compared with adults (Loske et al., 2022; Yoshida et al., 2022). Although relatively few transcriptional programs increased with age, this should not be interpreted as generalised immune suppression or senescence over childhood. Rather, the concurrent accumulation of memory lymphocytes and selective increases in metabolic and other functional programs suggest a progressive transition from a predominantly naïve and inflammatory immune phenotype towards one increasingly shaped by antigen experience and immune memory.

This study has several limitations. First, participants were children undergoing clinically indicated procedures, most commonly for suspected obstructive sleep apnoea (73%) or investigation of stridor (11%) and therefore do not represent an entirely healthy population. Second, the design is cross-sectional, so age-associated changes are inferred from differences between children rather than from within-child trajectories. Third, lower airway samples were less numerous: bronchial brushings were available from 16 children and BAL from eight, mostly under 10 years of age, which limited power for age analyses in these tissues and for several within-child comparisons. Finally, recovery of some rare populations, particularly neutrophils, was dominated by a small number of donors, so we restricted analyses of these cells to within-child comparisons. Larger, longitudinal cohorts with matched clinical data will be needed to confirm and extend these findings.

An important contribution of this study is the scale and breadth of the earlyAIR resource. Despite the increasing availability of single-cell reference atlases, children remain substantially under-represented in publicly available datasets, particularly within the respiratory system. Our analysis of CELL×GENE data identified only 192 healthy donors aged 1–16 years among 6,065 donors overall, including just 34 paediatric donors within respiratory datasets. By contributing data from 54 children across five respiratory tissues, earlyAIR substantially expands the publicly available paediatric respiratory database. The inclusion of multiple tissues, together with the collection of paired samples from a substantial proportion of participants, provides an opportunity to investigate both anatomical and inter-individual variation in the healthy paediatric airway. The earlyAIR dataset therefore represents more than a descriptive atlas of healthy paediatric airway cell populations. It provides a reference against which disease-associated changes can be investigated, including alterations in immune cell abundance, activation states and developmental trajectories. This will be particularly valuable for understanding childhood respiratory diseases, where distinguishing disease-associated inflammation from normal age-related immune variation remains a significant challenge.

## METHODS

### Ethics statement

The study was reviewed and approved by Royal Children’s Hospital Human Research Ethics Committee (HREC 88144). Written informed consent to participate in the studies was provided by the participants’ legal guardian/next of kin.

### Study participants

Samples were collected from 54 children undergoing general anaesthesia at the Royal Children’s Hospital, Melbourne, Australia. Participants spanned three age groups: preschool (1–5 years, *n* = 22), childhood (6–10 years, *n* = 18) and adolescence (11–16 years, *n* = 14), with ages ranging from 1.09 to 16.27 years. The cohort comprised 25 females (46.3%) and 29 males (53.7%). The most common indications for procedures were suspected obstructive sleep apnoea (OSA; 67%), stridor (11%), a history of tonsillitis (7.4%), and combined OSA and tonsillitis (7.4%). Clinical indications for procedures and medical histories obtained from parent questionnaires are summarised in Supplementary Table 1.

### Collection and processing of samples

Samples were collected at the time of clinically indicated procedures (bronchoscopy, tonsillectomy, and/or adenoidectomy). For palatine tonsils (“tonsils”) and adenotonsils (“adenoids”), tissues were removed by the operating team as per standard operating procedures, suspended in RPMI 1640 media supplemented with 2% fetal calf serum (FCS), and transferred on ice to the laboratory immediately on collection. For nasal brushings, samples were collected by a respiratory physician using a 3 mm cytology brush at the time of the procedure, suspended in cold RPMI 1640 media supplemented with 2% FCS, and transferred on ice to the laboratory immediately on collection. Bronchial brushings were collected by a respiratory physician using a 2 mm cytology brush and suspended in cold RPMI 1640 media supplemented with 2% FCS and transferred on ice to the laboratory immediately on collection. Bronchoscopy and bronchoalveolar lavage (BAL) were performed as previously described where indicated for investigation of stridor (Sly et al., 2013). This study used BAL from aliquots 2 and 3 from the right middle lobe. BAL samples were transferred on ice to the laboratory immediately on collection.

Detailed protocols for the collection and processing of each sample type are openly available online (protocols.io/workspaces/earlyAIR) which can be accessed individually, as follows: nasal and bronchial brushings (dx.doi.org/10.17504/protocols.io.5jyl8p379g2w/v1), BAL (dx.doi.org/10.17504/protocols.io.6qpvr8ox2lmk/v1), tonsils and adenoids (dx.doi.org/10.17504/protocols.io.3byl49ewjgo5/v1) (Liam Gubbels, 2024a, b; Shivanthan Shanthikumar, 2024). Briefly, cells were dislodged from nasal and bronchial brushes into media by pipetting for at least 1 minute. Cells were filtered through a 70 μmol cell strainer into a new 15 mL tube and centrifuged at 300 × *g* for 7 minutes at 4°C. Cells were counted using the LUNA-FL Dual Fluorescence cell counter and washed once more before aliquoting 0.5-2×10^6^ cells for scRNA-seq as described below. BAL samples were centrifuged at 300 × *g* for 7 minutes at 4°C. The cell-free supernatant was removed, and cells were resuspended in 10 mL of media. Cells were filtered through a 70 μmol cell strainer into a new 15 mL tube and centrifuged at 300 × *g* for 7 minutes at 4°C. Cells were counted using the LUNA-FL cell counter and washed once more before 0.5-2×10^6^ cells were aliquoted for scRNA-seq as described below. Tonsil and adenoid samples were processed in glass culture plates with 10 mL of media. First, visible blood clots, fat, and connective tissue were removed with forceps and scissors. Next, the tissues were minced into a fine paste using scissors in a fresh glass plate with fresh media and filtered through a 100 μm cell strainer into a 50 mL tube. Cells were centrifuged at 400 × *g* for 5 minutes at room temperature and resuspended in 8 mL of fresh media before layering onto Ficoll-Paque PLUS as per the manufacturer’s instructions. Cells were centrifuged at 400 × *g* for 30 minutes at room temperature with a slow acceleration and no brake. Cells at the interface between media and the Ficoll solution were collected into a new 15 mL tube and washed with media before counting using the LUNA-FL cell counter. Because of the large number of cells collected, cells were diluted to between 1:10 and 1:100 before counting. Finally, 1-10×10^6^ cells were aliquoted for scRNA-seq as described below.

### Preparation of samples for scRNA-seq and library sequencing

Single-cell RNA sequencing was done using the 10x Genomics Next GEM Single Cell Gene Expression Flex platform (10x Genomics, Pleasanton, CA, USA), following the manufacturer’s protocols without modification. Samples were fixed according to the manufacturer’s protocol and stored at −80°C for up to 6 months, in accordance with the recommended storage conditions. Samples were thawed and pooled by tissue type, with 16 samples per pool. Specifically, two pools of 16 samples were generated for each of the tonsil, adenoid and nasal brushing tissues, and one pool of 16 samples for bronchial brushings. BAL samples were processed as one pool of eight samples, with two barcodes assigned per sample. Details of the samples included in each pool and details of the sample types contributed per individual are provided in Supplementary Table 2. Each pool was loaded into a single lane of a 10x Genomics chip, targeting 128,000 cells per lane (8,000 cells per sample for pools of 16). Libraries were sequenced on an Illumina NextSeq 2000 using a P3 100 cycle kit, targeting a sequencing depth of 10,000 reads per cell.

### Software and statistical conventions

All analyses were performed in R (4.3.3) with Bioconductor (3.18) and are presented as an analysis website created with the workflowr (1.7.1) R package (Blischak et al., 2019); package versions were recorded with renv (1.1.4).

Single-cell data were handled with Seurat (5.0.3; SeuratObject 5.1.0; (Hao et al., 2024), linear models were fitted with limma 3.58.1; (Ritchie et al., 2015) and edgeR 4.0.16; (Chen et al., 2025) and gene sets (Hallmark, Gene Ontology biological process (GO:BP) and Reactome) were obtained from the Molecular Signatures Database MSigDB;(Liberzon et al., 2015) using msigdbr 24.1.0 ([MSigDB 2024.1.Hs]). Unless stated otherwise, P values were adjusted using the Benjamini–Hochberg procedure (Benjamini and Hochberg, 1995) and a false discovery rate (FDR) below 0.05 was considered significant. Figures were drawn with ggplot2 3.5.2; (Wickham, 2016), patchwork 1.3.1, ggrepel 0.9.6, ggforce 0.5.0, ggpattern 1.1.4, scattermore 1.2 and ComplexHeatmap 2.18.0; (Gu et al., 2016).

Throughout, a sample is the cells from one child and one tissue, and compartments are lymphoid (tonsils and adenoids) and mucosal (nasal brushings, bronchial brushings and BAL). Each sequencing batch contained samples from a single tissue.

### Quality control, integration, clustering and cell type annotation

#### Quality control and doublet removal

Reads were processed with Cell Ranger multi 7.1.0 and the Cell Ranger filtered feature-barcode matrices were used as input. Matrices were loaded per batch as SingleCellExperiment objects. Ambient RNA contamination was removed with decontX 1.0.0, Bioconductor 3.18; (Yang et al., 2020). run per batch on the Cell Ranger filtered matrix without a separate background matrix. The decontaminated counts replaced the original counts for all downstream analysis, with the original counts retained as a raw_counts assay in the SingleCellExperiment objects. Quality control was then performed on each batch independently using scater (1.30.1), scran (1.30.2) and scuttle (1.12.0) (McCarthy et al., 2017) (Amezquita et al., 2020; Lun et al., 2016). Droplets with fewer than 250 total counts after decontamination were removed. Outlier droplets in terms of mitochondrial read percentage, computed over genes matching ^MT, were detected as being more than 3 median absolute deviations (MADs) above the median value of the metric within each batch (isOutlier, type = “higher”, nmads = 3) and were removed. Within-batch doublets were identified with scDblFinder 1.16.0; (Germain et al., 2022) with clustering enabled (clusters = TRUE). The doublet-rate standard deviation was set to 1 (dbr.sd = 1), effectively removing the constraint imposed by the expected doublet rate. This was done because probe-barcode multiplexing makes the default droplet-loading-based doublet-rate assumption inapplicable.

#### Normalisation, integration and atlas-level clustering

Normalisation, dimensionality reduction and clustering were performed using Seurat (5.0.1.9009 for preprocessing and subclustering; 5.0.3 for the analyses presented here (Hao et al., 2024). Counts were log-normalised using NormalizeData, the 2,000 most variable genes were selected using FindVariableFeatures, and data were scaled using ScaleData, followed by principal component analysis using RunPCA. Reference-based cell type predictions were generated using RunAzimuth from Azimuth 0.5.0 (Hao et al., 2021), with tissue-matched references: the human tonsil reference (Massoni-Badosa et al., 2024) for tonsils and adenoids, and the Human Lung Cell Atlas reference (Sikkema et al., 2023) for nasal brushings, bronchial brushings and bronchoalveolar lavage (BAL). Azimuth mapping was performed both before and after doublet removal, providing reference-based predictions to support subsequent cell type annotation. For the three tissues spanning two batches, batch-associated variation was corrected using harmony 1.2.3 (Korsunsky et al., 2019) implemented through RunHarmony with batch as the grouping variable and all other parameters set to package defaults; the two single-batch tissues required no correction. The five tissue objects were subsequently merged into a single object, with no additional integration across tissues. The combined object was subjected to PCA and visualised using UMAP (RunUMAP, dims = 1:30, reduction = “pca”). Clustering was performed using FindClusters with the smart local moving (SLM) algorithm (algorithm = 3). Ten clustering resolutions spanning 0.1–1.0 were evaluated using clustree 0.5.1 (Zappia and Oshlack, 2018) and a resolution of 0.4 was selected based on cluster stability.

Following initial clustering, additional clusters enriched for doublets were identified and removed. These contained cells initially classified as singlets by scDblFinder but were dominated by doublet-associated profiles. The filtered object was subsequently re-scaled, and PCA, UMAP and clustering were recalculated, resulting in a final atlas comprising 567,408 cells. Level 1 clusters were consolidated into four broad lineages: B cells, T /NK cells, myeloid cells, and epithelial/stromal cells.

#### Lineage-specific subclustering

Each lineage was independently subsetted into a separate Seurat object and re-normalised and re-scaled before lineage-specific dimensionality reduction and clustering. PCA, UMAP (using 30 principal components, with lineage-specific reduction names) and SLM clustering were performed independently for each lineage. Ten clustering resolutions spanning 0.1–1.0 were evaluated using clustree, with resolutions selected based on cluster stability and biological interpretability. The selected resolutions were 0.5 for T/NK cells, 0.1 for B cells, 0.1 for myeloid cells and 0.05 for epithelial cells. Additional population-specific subclustering was performed for CD4 T and NK cells (0.5), CD8 T cells (0.1), naive B cells (0.1, followed by FindSubCluster), memory B cells (0.4), cycling germinal centre (GC) B cells (0.1), non-cycling GC B cells (0.3), plasma B cells (0.1), macrophages (0.2), and ciliated and non-ciliated epithelial cells (0.1).

#### Cell type annotation

Cell identities were assigned through an integrated approach combining unsupervised clustering, reference-based cell type prediction and expert manual curation. Cluster marker genes were identified using FindAllMarkers with presto 1.0.0. Candidate identities were independently inferred using tissue-matched Azimuth references and CellTypist 1.7.1; (Domínguez Conde et al., 2022), applying five reference models: the paediatric/adult COVID-19 airway model (PaediatricAdult_COVID19_Airway.pkl), human tonsil model (Cells_Human_Tonsil.pkl), immune model (Immune_All_Low.pkl), lung-airway model (Cells_Lung_Airway.pkl) and lung atlas model (Human_Lung_Atlas.pkl). For CellTypist, lineage-specific counts were exported to AnnData, normalised to 10,000 counts per cell and log-transformed using scanpy 1.11.3 (Wolf et al., 2018).

Reference predictions were treated as supporting evidence rather than definitive assignments and evaluated alongside cluster marker expression and canonical lineage and subset markers. Where predictions disagreed, marker expression and expert assessment took precedence. Final annotations were established through investigator consensus, incorporating expertise in airway epithelial biology and mucosal and lymphoid immunology. Cell identities were organised into a three-level hierarchical classification, with each level refining the preceding annotation (Supplementary Figure 2.2B). Clusters that could not be confidently resolved to a single identity were either assigned to their parent-level annotation or retained as distinct subsets with numeric suffixes (e.g. Naive B_1 and Naive B_2).

### Genetic ancestry

Genetic ancestry was inferred for 50 participants for whom sufficient residual sample was available for DNA extraction. DNA extraction, sequencing and genetic ancestry inference were performed by Gencove according to their previously published protocol (Li et al., 2021).

### Representation of children in public single-cell references

Donor metadata for healthy donors (disease = normal) were retrieved from the CZ CELLxGENE Discover Census (1.16.1/release-“2025-01-30”) and reduced to distinct combinations of donor, tissue (tissue_general) and development stage. Tissues were assigned to 12 body systems and development stages to four age groups (fetal/antenatal; infants under 1 year; children aged 1–16 years; adults over 16 years) by keyword matching. Donors with no assigned body system or age group were excluded, and each donor was counted once per body system and age group, so a donor annotated with more than one age group was counted in each.

### Comparisons between lymphoid and mucosal compartments

#### Cell type composition

Differences in composition between compartments were tested with sccomp 2.1.30 (Mangiola et al., 2023) for B-cell subsets (Level 1), FCRL4/5-high memory B-cell subsets (Level 3) and T/NK subsets (Level 3). Per-sample cell counts were modelled with the formula ∼0 + compartment + (1 | donor) with a bimodal mean–variability association, and the contrast lymphoid − mucosal was tested. Results are reported as the estimated compositional effect, its 95% credible interval and the posterior probability of no difference (pH0); subsets with pH0 < 0.05 considered significant.

#### Pseudobulk differential expression

For FCRL4/5-high memory B cells and CD4 tissue-resident memory T (TRM) cells, raw counts were summed per child and compartment with the Seurat AggregateExpression function, so that a child’s tonsil and adenoid cells formed one lymphoid sample and their mucosal cells one mucosal sample. Mitochondrial genes were removed, genes were filtered with the edgeR filterByExpr function using compartment as the group (Chen et al., 2016) and libraries were normalised by the trimmed mean of M-values (TMM) method (Robinson and Oshlack, 2010). Because most children contributed both a lymphoid and a mucosal sample, samples from the same child were treated as correlated: voom precision weights (Law et al., 2014) and the consensus within-child correlation: limma duplicateCorrelation;(Smyth et al., 2005) were each estimated twice, alternately, as recommended in the limma User’s Guide, and a linear model with compartment as the explanatory variable was then fitted with child as a blocking factor. Moderated t-statistics were computed with robust empirical Bayes estimation of the gene-wise variances (Phipson et al., 2016). Genes changing by more than 1.5-fold between compartments were identified with TREAT (McCarthy and Smyth, 2009); robust, FDR < 0.05; for CD4 TRM cells, for display, genes changing by more than 2-fold were also identified in the same way.

#### Gene set testing

Whole gene sets were tested on the same pseudobulk fits with camera (Wu and Smyth, 2012), a competitive test that allows for inter-gene correlation (default preset correlation of 0.01), using all 50 Hallmark sets for both cell types and, for CD4 TRM cells, also GO:BP and Reactome sets with 10–500 genes among the tested genes; FDR was computed within each collection.

For CD4 TRM cells, over-representation of gene sets among the genes changing by more than 1.5-fold (TREAT FDR < 0.05) was tested separately for genes higher in each compartment, using a one-sided hypergeometric test implemented with the limma kegga function with user-supplied gene sets and no covariate trend. The universe was the set of genes tested in the pseudobulk model; Hallmark, GO:BP and Reactome sets were restricted to tested genes and kept if they contained 5–500 of them, and FDR was computed within each collection and direction.

### Age-associated changes

Sequencing batch was included as a covariate in all age models, so that age effects were estimated within batch. BAL was excluded from the age models because only eight children were sampled, seven of whom contributed no other tissue.

#### Cell type composition within compartments

For B-cell and T/NK subsets compared between compartments, each sample’s cells were counted in each subset and expressed as a proportion of the parent population: all B cells (germinal centre (GC) B cells, cycling plus non-cycling; memory B cells at Level 2; other subsets at Level 1), FCRL4/5-high memory B cells (Level 3 subsets; samples with at least 20 FCRL4/5-high cells), CD4 T cells or CD8 T cells (Level 3 subsets; the two naïve CD4 T clusters merged). Proportions were logit-transformed with a pseudocount of 0.5 as in propeller (Phipson et al., 2022). Within each compartment, limma linear models with batch and age (years) as covariates were fitted (batch omitted where all samples came from one batch), with child as a blocking factor (duplicateCorrelation) where a child contributed more than one sample, robust empirical Bayes moderation and FDR across subsets within the compartment. Compartments with fewer than six samples and subsets with identical values in every sample were not tested.

#### Cell type composition within tissues

For each lineage, every population at the annotation level of the gene expression analysis (below) was expressed as a logit proportion of the lineage in each sample, as above. Each tissue was analysed separately with limma, using batch and age as covariates (age only for bronchial brushings, which were sequenced in one batch), robust empirical Bayes moderation and FDR across populations within the tissue (Figures 5D and 6A, C).

#### Pseudobulk samples for gene expression

Age-associated gene expression was analysed for each population in each tissue, using Level 2 annotations for B, myeloid and epithelial/stromal cells and Level 3 annotations for T/NK cells (with the two naïve CD4 T clusters merged). Raw counts were summed per child (one sample per child and tissue), and a population was analysed in a tissue if at least eight children contributed at least 10 cells each. Mitochondrial genes were retained.

#### Differential expression with age

For each population, genes were filtered with filterByExpr (without a design matrix) and libraries were normalised with TMM. Log-CPM values were modelled with voomWithQualityWeights (Liu et al., 2015), which estimates a quality weight for each sample and down-weights rather than excludes lower-quality samples. The design was ∼ batch + sex + age (age in years); batch was omitted for bronchial brushings and sex was omitted when fewer than two children of either sex were present. Moderated t-statistics for the age coefficient were computed with robust empirical Bayes moderation, and FDR was computed within each population. Age effects are reported as log2 fold change per year.

#### Gene set testing with age

camera was applied to the same weighted fits, with age as the contrast, testing Hallmark, Reactome and GO:BP sets with 10–300 genes among the tested genes together, with FDR computed across all sets within each population.

#### Plasma B cells in tonsils and adenoids combined

To estimate an age effect common to tonsil and adenoid plasma B cells, pseudobulk samples from both tissues were filtered and normalised together and fitted with the design ∼ batch + sex + age, with child as a blocking factor (22 of 32 children contributed both tissues). Sample quality weights and the within-child correlation were estimated as previously described, followed by robust empirical Bayes moderation. Tissue-specific age effects were tested by fitting a separate age slope for each tissue ( batch + sex + tissue:age) and testing the difference between the two slopes. Agreement between the separate tonsil and adenoid fits was summarised as the Spearman correlation of their moderated t-statistics for age, across genes tested in both. Gene sets were tested on the moderated t-statistics of the combined model with cameraPR (Wu and Smyth, 2012), for Hallmark, Reactome and GO:BP sets with 10–300 tested genes, with FDR across all three collections.

### Per-child gene set scores

#### Score calculation

Gene set scores were computed for each child in every population with at least 12 children, from pseudobulk log-CPM values filtered and normalised as for the age model. Each gene’s log-CPM values were z-scored across the children in the population, and a child’s score was the mean of these z-scores over the genes in the set. Two versions of the score were then derived. Unadjusted scores were used to test within-child correlations (below). Adjusted scores were used to describe age trends: the score was regressed on batch, sex and age by least squares (omitting batch or sex as in the age model), and the fitted batch and sex terms were subtracted. Both versions were finally z-scored across the children in the population.

#### IFN-α response with age

Adjusted Hallmark IFN-α response scores were averaged for each child in two ways: over the populations of each lineage within each tissue (epithelial/stromal populations in nasal and bronchial brushings only), and over all of the child’s populations. For the per-lineage averages, association with age was summarised by the Spearman correlation for each lineage and tissue and by the age coefficient of a linear model of score on tissue and age for each lineage. For bronchial brushings, the Spearman correlation was also recomputed leaving out each child in turn. To test whether the decline with age was driven by a few children, the 10% of children (rounded up) with the highest average over all populations were excluded. Spearman correlations with age were then recomputed for the per-child averages and for each population separately (FDR across populations).

#### IFN-α response in BAL

BAL was not included in the age models. Pseudobulk samples were created as above for populations with at least 10 cells in at least six of the eight children (14 populations), and adjusted IFN-α scores were computed as above (sex only, as BAL was sequenced in one batch).

### Within-child correlations

#### Partial Spearman correlation

Correlations between two features measured in the same children were tested with partial Spearman correlation (ppcor 1.1, pcor.test with method = “spearman”) (Kim, 2015) of the unadjusted per-child values, with age and sequencing batch as covariates. Batch entered as indicator variables for the batch of each tissue’s sample (for comparisons within one sample, a single batch term), and aliased covariate columns were removed. Unadjusted Spearman correlations were also computed, and robustness was assessed by recomputing the partial correlation leaving out each child in turn.

#### Features and inclusion

Cell abundances were proportions of a parent population within each sample, logit-transformed as in propeller (Phipson et al., 2022) with a pseudocount of 0.5 added to each category. For CD4 follicular T cells (CD4 TFH, CD4 TFH-mem and GC-Tfh-OX40) and CD8 Tf cells among T/NK cells, GC B cells (cycling and non-cycling) among B cells, and MCTC-like cells among mast cells, the categories were the population and the rest of its parent population. For mast cells and recruited myeloid populations among myeloid cells, the categories were all myeloid subsets. Follicular T and GC B cells were measured within each tonsil or adenoid sample. Children were included if a tissue contained at least 10 mast cells (MCTC-like fraction) or at least 20 myeloid cells (myeloid populations), and myeloid proportions were z-scored for the ligand–partner comparisons. Gene set scores across tissues were the unadjusted per-child scores averaged over the child’s populations with at least 12 children in each tissue, requiring at least two populations per child and tissue. Single genes were per-child log-CPM values z-scored across children within the population.

### Myeloid cell analyses

#### Mast cell abundance

The number of mast cells among myeloid cells in each sample (all five tissues) was modelled with a binomial generalised linear mixed model lme4 2.1-0; (Bates et al., 2015) optimiser bobyqa, with tissue and sample sequencing depth as fixed effects and random intercepts for child and for sample (an observation-level effect for overdispersion). Sequencing depth was derived from each cell’s log(1 + UMI count) centred on the median of its cell type, so that it did not encode mast cell identity, summarised as the sample median and z-scored across samples. The tissue effect was tested by a likelihood ratio test against the model without tissue. Estimated proportions per tissue were computed at average depth, with 95% Wald confidence intervals on the logit scale back-transformed to proportions.

#### Mast cell phenotype

Mast cells with at least one UMI of *CMA1* (chymase) or *CTSG* (cathepsin G) were classed as MCTC-like. The probability that a mast cell was MCTC-like was modelled per cell with a binomial generalised linear mixed model with tissue and log(1 + UMI count) as fixed effects and a random intercept for child; the tissue effect was tested by likelihood ratio test, and estimated proportions were computed at the median depth as above. Because each batch contained a single tissue, tissue effects in this and the previous model include batch effects. Chymase expression (the mean log-normalised expression of *CMA1* and *CTSG* per cell, averaged per child and tissue for children with at least 10 mast cells) was compared across tissues with a Kruskal–Wallis test.

#### Interferon-stimulated gene score

A score for six interferon-stimulated genes (ISGs; *IRF1*, *GBP1*, *IFITM2*, *ISG15*, *IFIT3* and *IFITM3*) that mark an interferon-activated neutrophil state (Montaldo et al., 2022) was computed for each myeloid cell with the Seurat AddModuleScore function (Tirosh et al., 2016). Scores were averaged per child, tissue and group (neutrophils, monocytes and all other myeloid cells), for groups with at least 10 cells. Within each tissue, neutrophils and monocytes were each compared with the other myeloid cells, and neutrophils with monocytes, using two-sided Wilcoxon signed-rank tests of the paired within-child differences; P values were not adjusted.

### Use of artificial intelligence

Claude Opus 5.5 [medium] (Anthropic) was used in the preparation of this manuscript and the associated analysis code. For the analysis codebase, Claude assisted in implementing and refining R code for statistical analyses and figure generation, and in adding documentation for readability. Claude was also used to check figure legends and Results text against the figures, and draft portions of the Methods section by interrogating analysis code to extract accurate function names, package names, parameters and version numbers. All AI-generated code and text were reviewed, tested and edited by the authors, and all scientific interpretations and conclusions are the authors’ own.

## Data and code availability

Data and code availability will be released upon publication. Processed single-cell data, Cell Ranger filtered feature-barcode matrices, quality control reports and all analysis code will be made publicly available through CZ CELLxGENE Discover, Zenodo and GitHub, respectively.

## Acknowledgements

We thank the children and parents who participated in our studies, without whom this work would not exist. This work was funded by Chan Zuckerberg Initiative Single-Cell Biology Grant (2021–237883).

## Notes

### Competing Interest Statement

The authors have declared no competing interest.

