## Supplementary Figures for "Single-cell profiling of five paediatric airway tissues reveals shared and tissue-specific immune programs that evolve from infancy to adolescence"

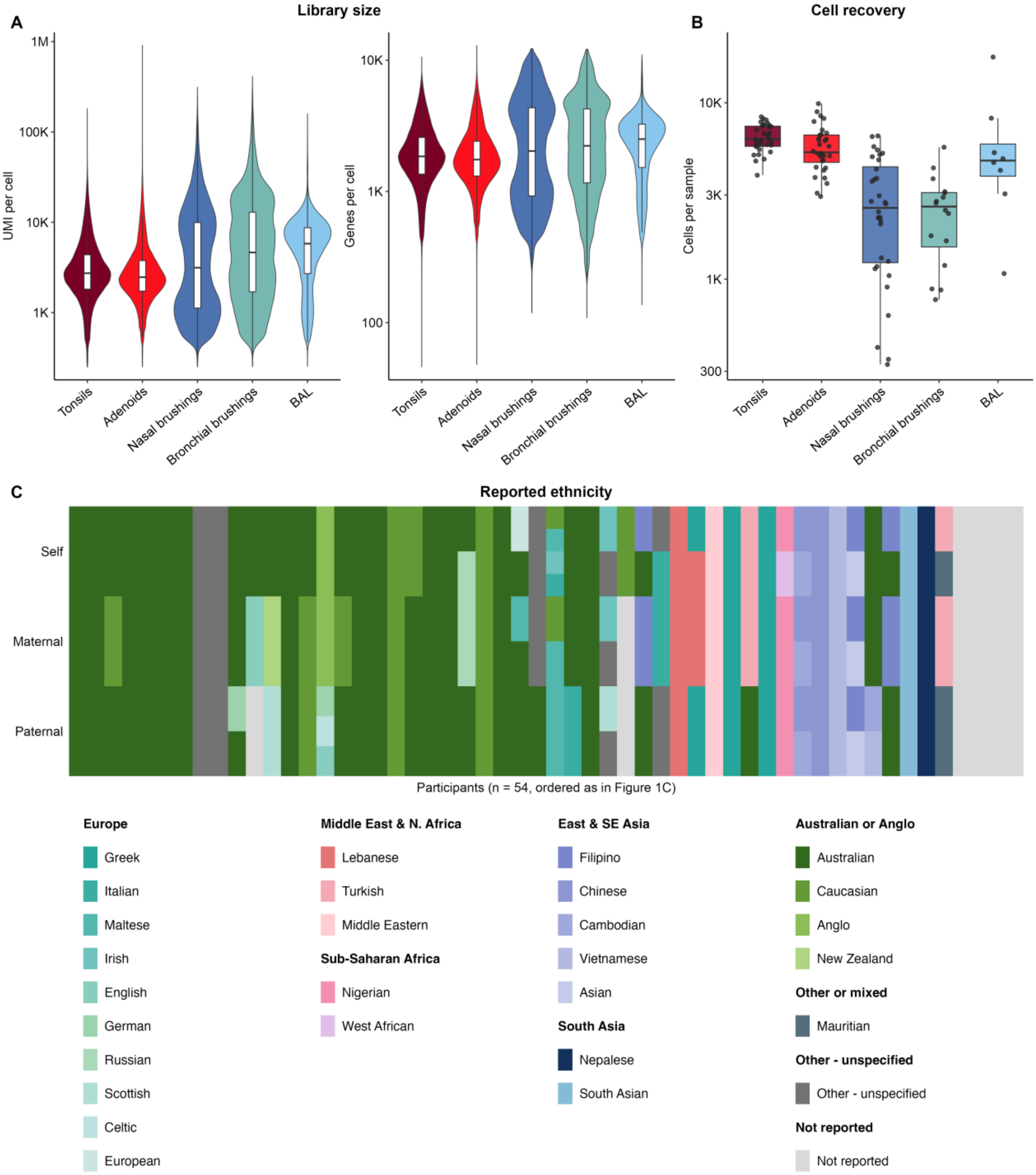



**Supplementary Figure 1.1. Sample quality, genetic ancestry and self-reported ethnicity.** **(A)** UMI and genes detected per cell, by tissue; violins, full distribution; boxes, median and interquartile range **(B)** Cells recovered per sample, one point per donor × tissue sample; n = 120 samples from 54 children. **(C)** Self-reported ethnicity of child, mother and father, ordered as in Figure 1C.

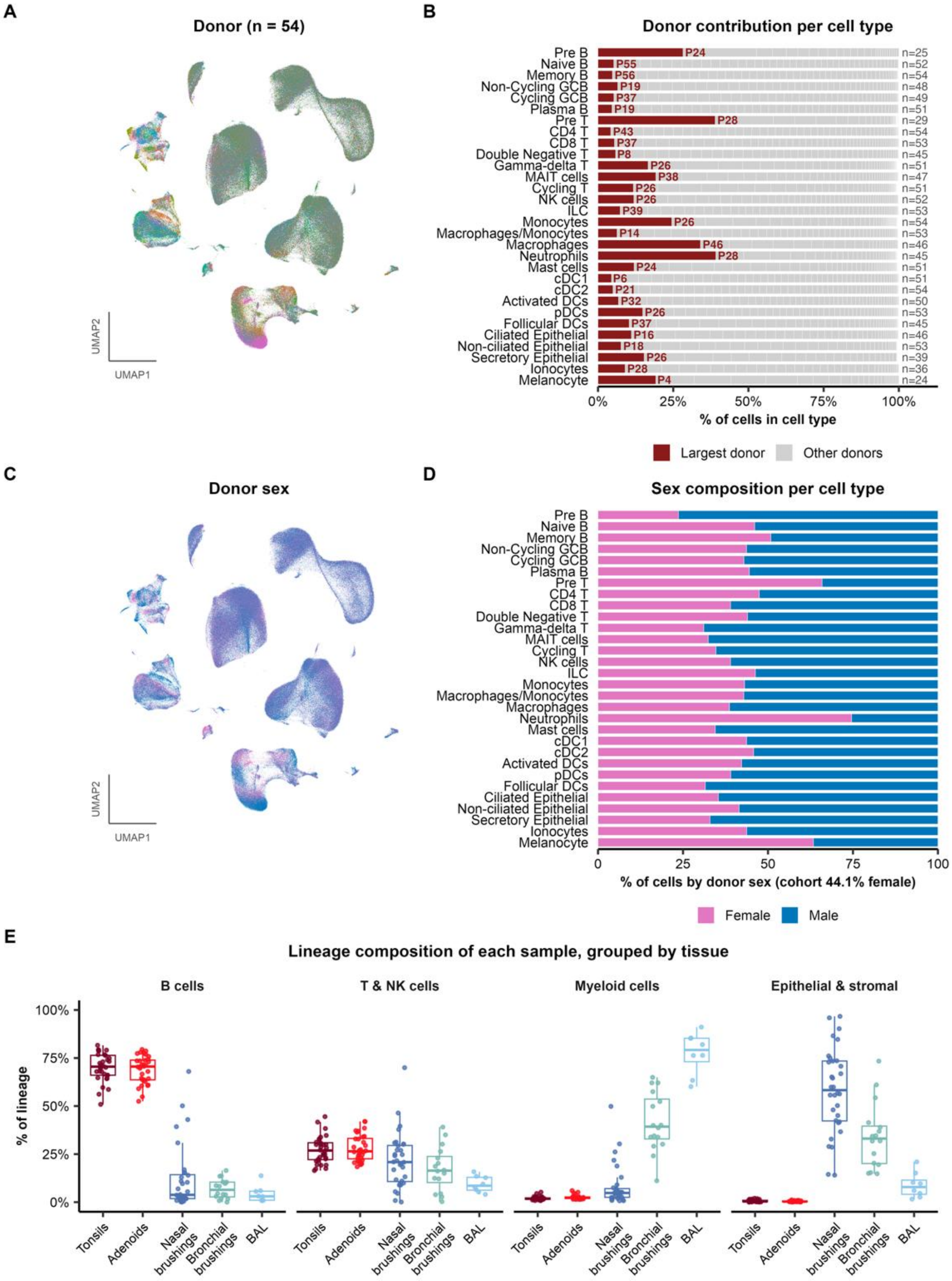


**Supplementary Figure 2.1. Sample characteristics across cell lineages. (A)** UMAP of all cells coloured by donor (n = 54 donors represented). **(B)** Donor contribution to each Level 1 cell type, shown as percentage of cells; largest donor highlighted in red with participant ID, grey bars represent other donors (n = number of unique donors per cell type). **(C)** UMAP coloured by donor sex. **(D)** Sex composition per cell type showing percentage of cells contributed by female (pink) and male (blue) donors; baseline cohort sex distribution noted (44.1% female). **(E)** Lineage composition of each sample grouped by tissue type (tonsils, adenoids, nasal brushings, bronchial brushings, BAL); each point represents a single donor-tissue sample.

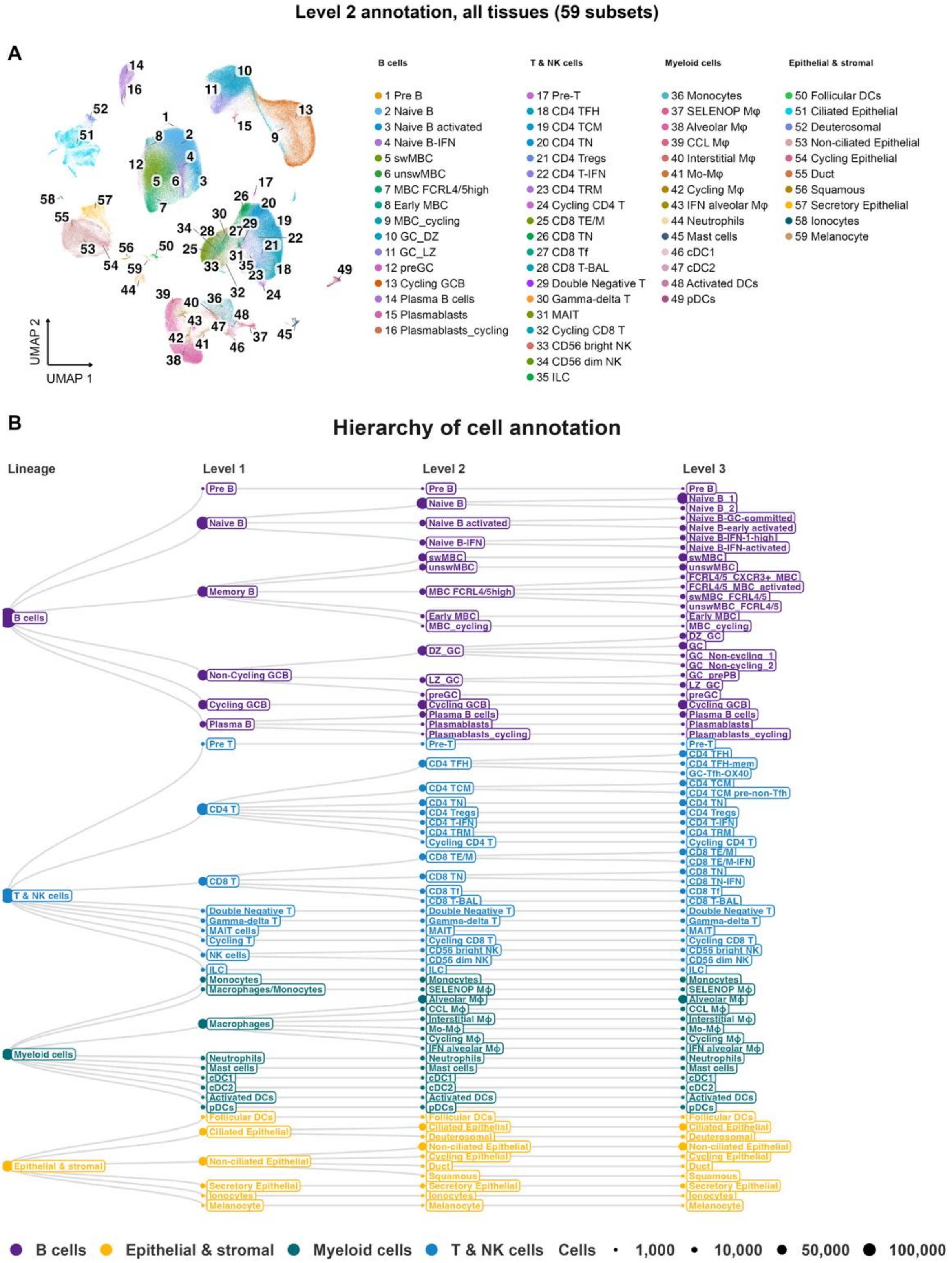



**Supplementary Figure 2.2. Hierarchical annotation of cell types across three levels. (A)** UMAP of all cells coloured by Level 2 cell type annotation (59 subsets), **(B)** Hierarchical tree illustrating the relationships between the different annotation levels (Lineage, Level 1, Level 2, and Level 3). Node size is proportional to cell number, and connecting lines indicate relationships between successive annotation levels.

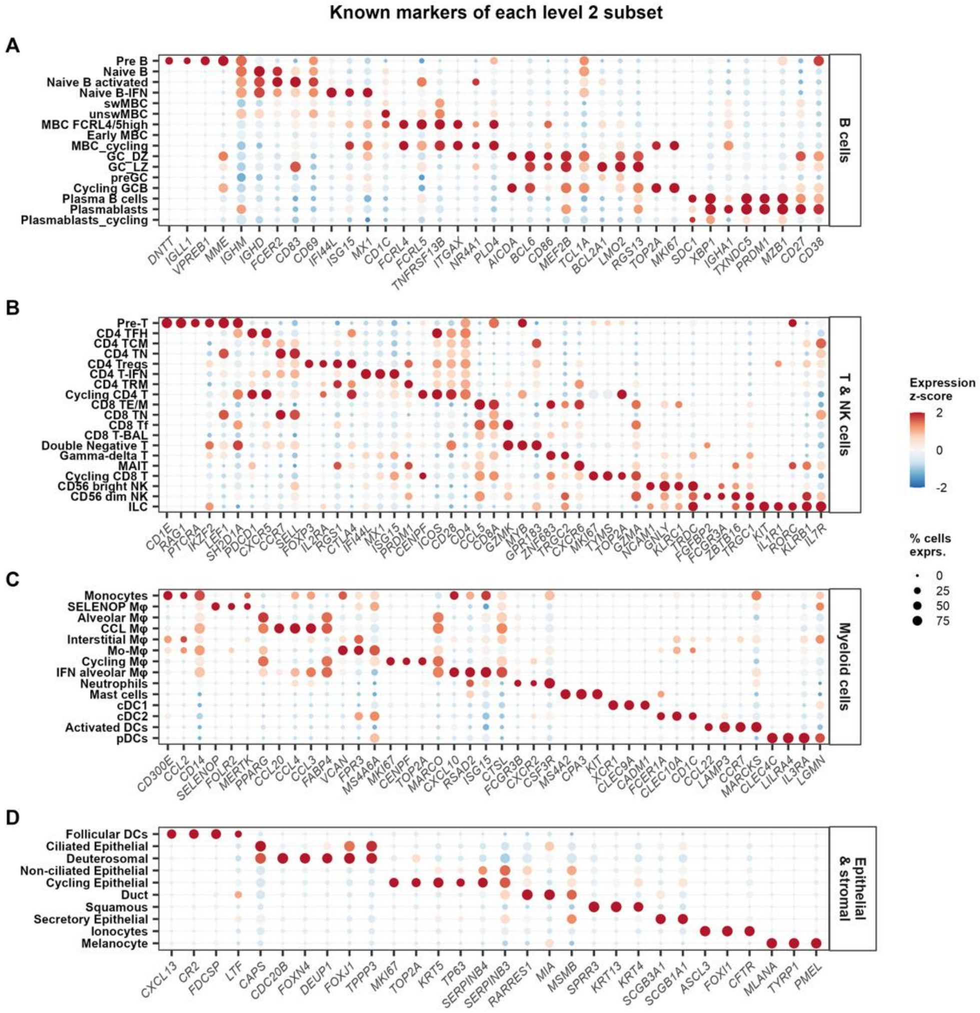


**Supplementary Figure 2.3. Marker gene expression across Level 2 cell subsets.** Dot plots showing the expression of canonical marker genes across Level 2 cell subsets, grouped by lineage: **(A)** B cells, **(B)** T & NK cells, **(C)** myeloid cells, and **(D)** epithelial & stromal cells. Dot size indicates the percentage of cells expressing each gene, and colour represents the mean expression z-score within each lineage (red, higher expression; blue, lower expression).

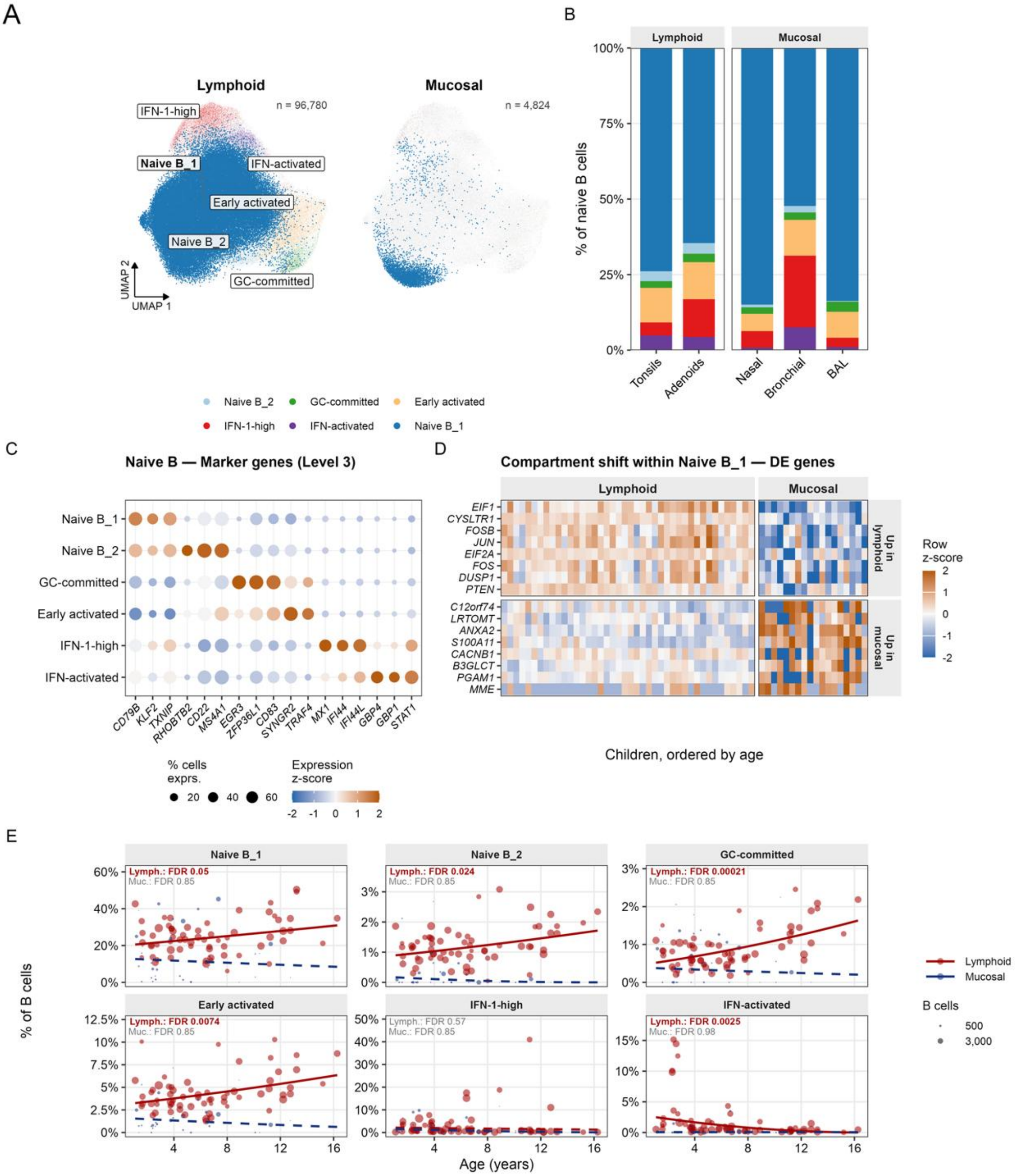


**Supplementary Figure 3.1. Naive B cell heterogeneity across lymphoid and mucosal tissues. (A)** UMAP of Naive B cells (L3 annotation) split by compartment. **(B)** Stacked bar plots showing the relative proportions of Naive B L3 subsets across individual tissues, grouped by lymphoid and mucosal compartments. **(C)** Dot plot showing the expression of marker genes distinguishing the six Naive B L3 subsets. Dot size represents the percentage of cells expressing each gene, while colour indicates mean expression z-scores across subsets. **(D)** Heatmap of differentially expressed genes between lymphoid and mucosal Naive B_1 cells. Samples are ordered by donor age. The top eight genes enriched in each compartment (greater than 1.5-fold difference; limma analysis) are shown, with expression scaled per gene as z-scores. **(E)** Age-associated changes in the proportions of six Naive B L3 subsets across lymphoid (red solid line) and mucosal (blue dashed line) compartments. Each point represents an individual donor–tissue sample, with point size proportional to the number of cells. FDR-adjusted p-values and estimated trend slopes are shown for each subset.

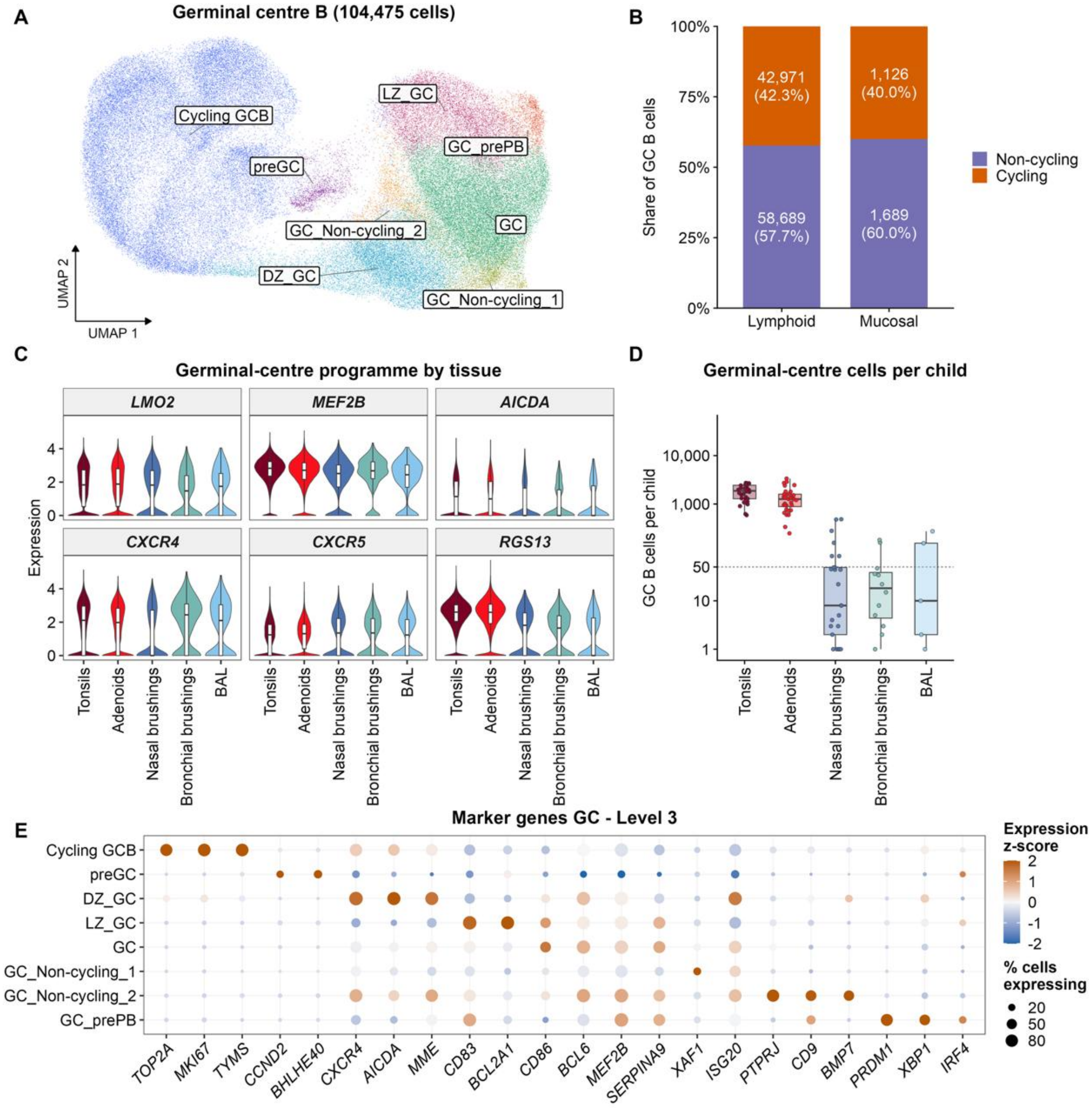


**Supplementary Figure 3.2. Germinal centre B cell heterogeneity across tissues**. **(A)** UMAP of germinal centre (GC) B cells (104,475 cells) coloured by Level 3 (L3) annotation, showing eight GC subsets encompassing light zone (LZ), dark zone (DZ), pre-plasma B (prePB) and pre-GC states, alongside cycling and non-cycling populations. **(B)** Stacked bar plot showing the proportions of cycling and non-cycling GC B cells across lymphoid and mucosal compartments, with absolute cell counts and percentages indicated for each population. **(C)** Expression of six GC-associated marker genes (LMO2, MEF2B, AICDA, CXCR4, CXCR5 and RGS13) across five tissues. Violin plots show tissue-specific expression patterns. **(D)** GC B cell abundance per donor across tissues, displayed on a log scale. Each point represents an individual donor–tissue sample; boxes indicate the median and interquartile range, highlighting differences in GC B cell abundance between lymphoid and mucosal tissues. **(E)** Dot plot showing marker gene expression across eight GC L3 subsets. Dot size represents the percentage of cells expressing each gene, while colour indicates mean expression z-scores within each subset.

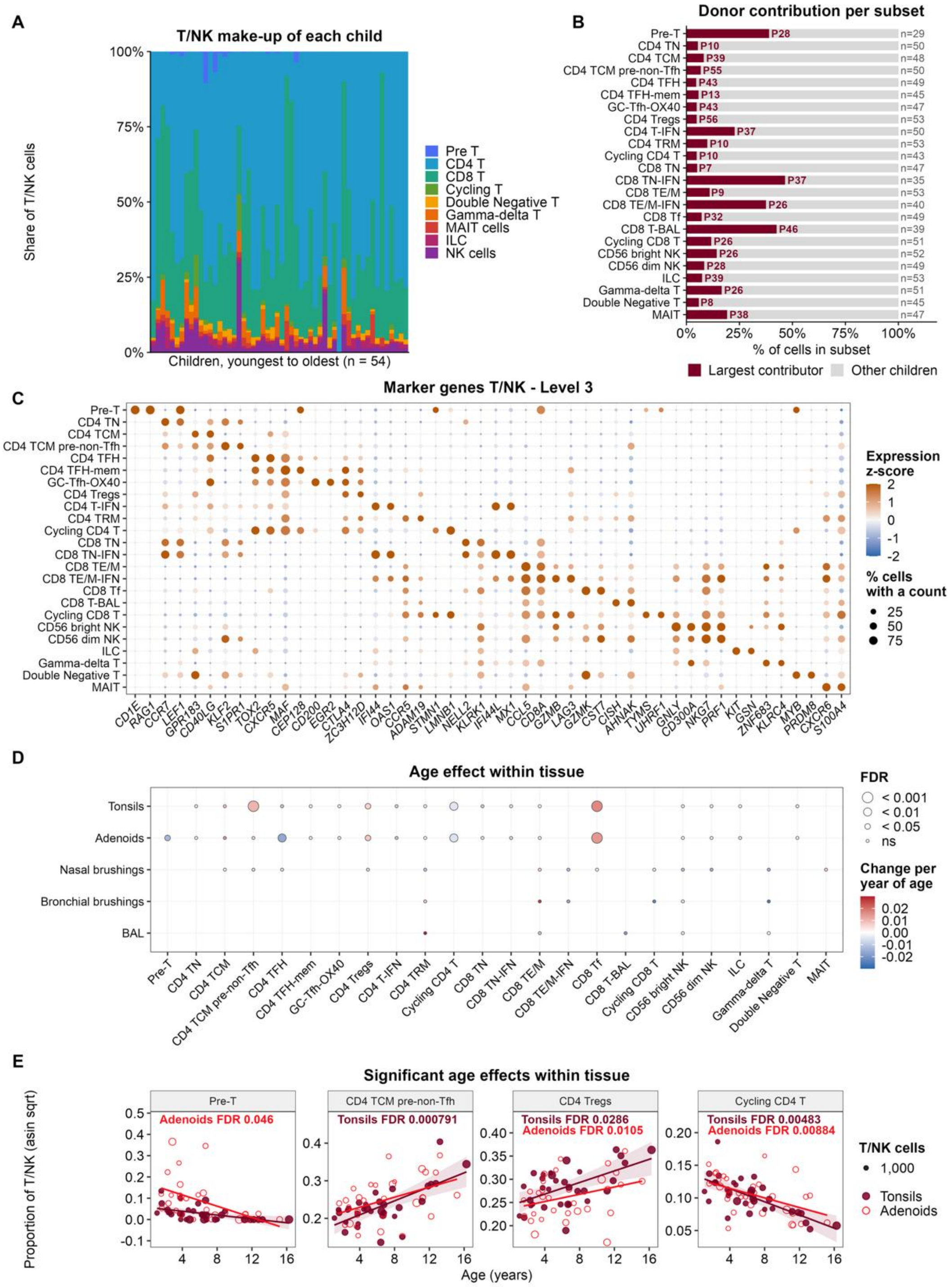


**Supplementary Figure 4.1. T/NK lineage annotation, donor support and age effects**. **(A)** Level 1 T/NK composition per participant, ordered youngest to oldest. **(B)** Donor contribution to each level 3 subset, showing the largest contributor (dark red) and remaining participants (grey); n indicates the number of participants (out of 54) represented. **(C)** Two marker genes per level 3 subset (24 subsets). **(D)** Age-associated changes in subset abundance across tissues, modelled using arcsine-square-root-transformed proportions with age and batch as covariates, including donor blocking where applicable. Only subsets with at least 200 cells per tissue were tested (61 fits). Dot fill indicates the age effect and size indicates FDR. **(E)** Age-associated abundance trends for four significant subsets not shown in Figure 4H, across significant lymphoid tissues; point size indicates sample T/NK cell counts. Lines show fitted trends; FDR values are from (D).

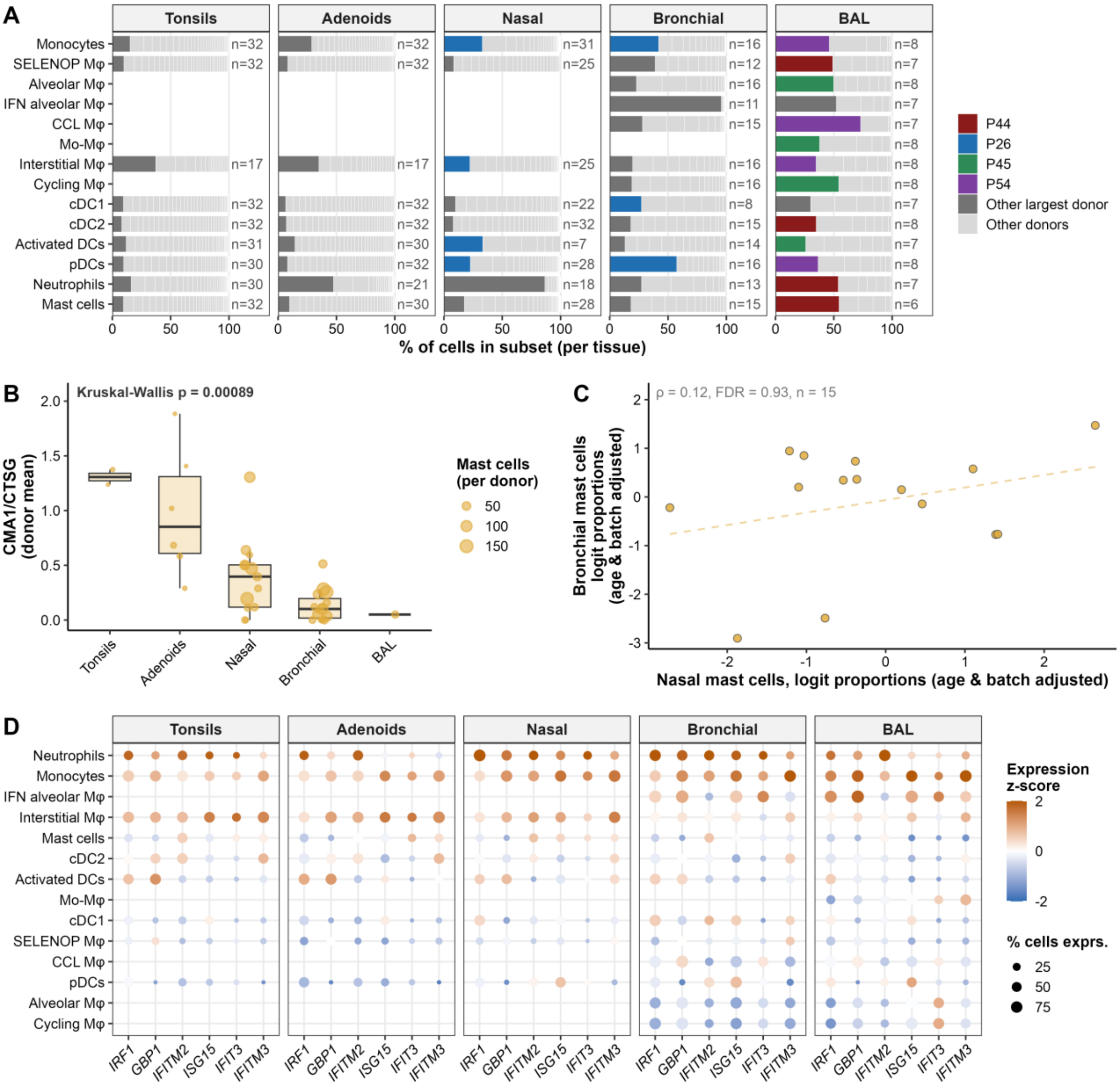


**Supplementary Figure 5.1. Myeloid subsets, donor contributions, mast cell associations and interferon-stimulated genes.** **(A)** Donor contribution to each subset in each tissue; donors who are the largest contributor ($\geq 40\%$ of cells) to two or more subsets are coloured and labelled by participant ID; n, number of donors. **(B)** Mean chymase (CMA1/CTSG) expression per donor, by tissue (point size, mast cells); Kruskal–Wallis p. **(C)** Mast cell abundance (logit proportion of myeloid cells) in paired nasal and bronchial brushings from the same children ($n = 15$). Each point represents an individual child, with batch and age effects removed for display. Partial Spearman $\rho$ (adjusted for age and batch) and FDR; dashed line, FDR $\geq 0.05$. **(D)** Expression of interferon stimulated genes across myeloid cell types and tissues.

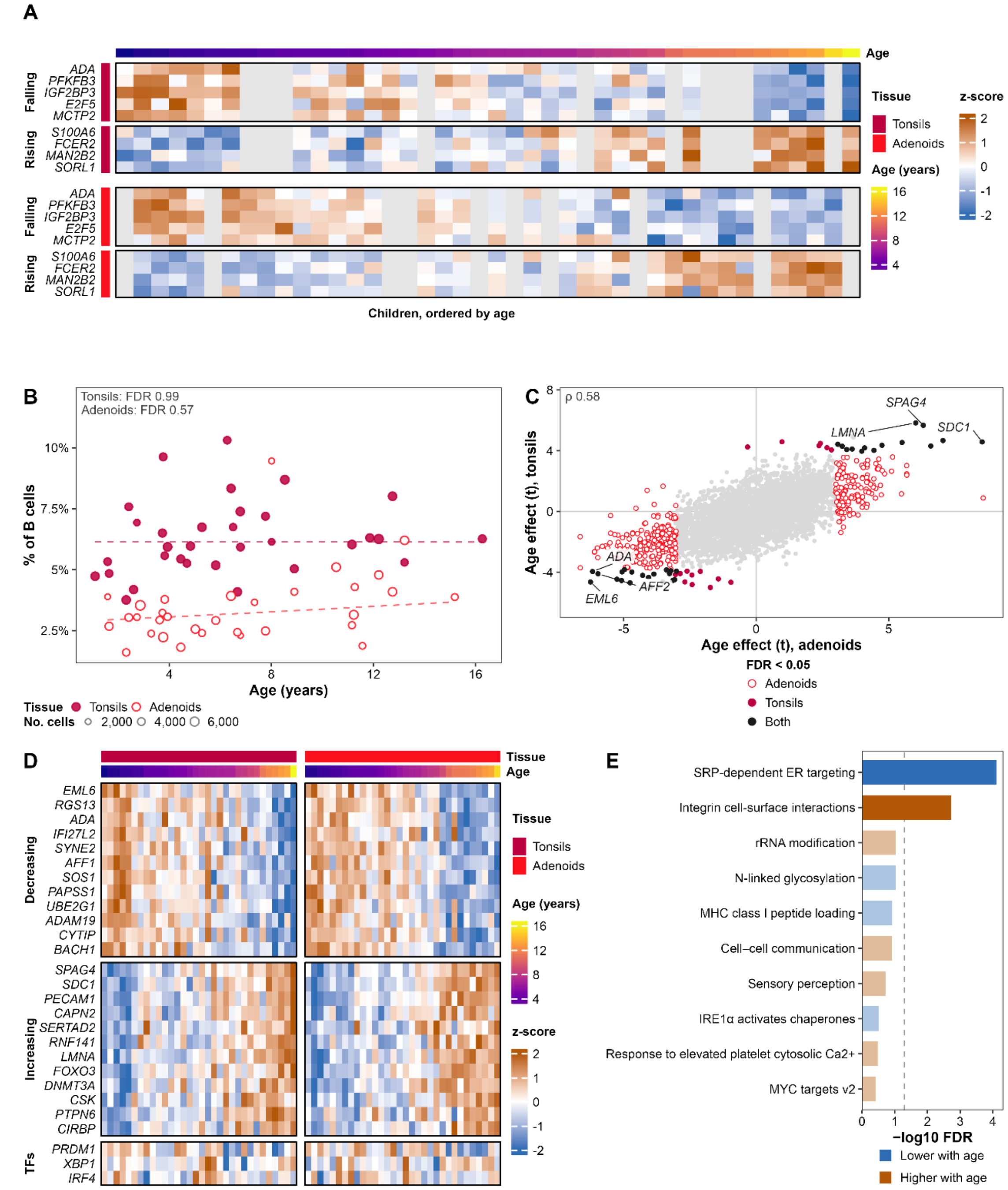


**Supplementary Figure 6.1. Lymphoid B cells: shared age-associated genes and plasma cell state.** **(A)** Genes changing with age (FDR $< 0.05$) in at least four B cell populations in both tonsils (top) and adenoids (bottom), always in the same direction. Each value is the mean z-score of batch- and sex-adjusted expression across the B cell populations in which the gene changes. Columns are children ordered by age; grey, not sampled. **(B)** Visualisation of age-associated changes in plasma B cell proportions (% of B cells) in tonsils (filled) and adenoids (open). Each point represents an individual child, with point size indicating the number of B cells analysed; dashed lines, not significant (FDR $\geq 0.05$). **(C)** Age effects (moderated t) for each gene in plasma B cells, adenoids (x) against tonsils (y), from separate models for each tissue. Genes are coloured by the tissue in which they change with age (FDR $< 0.05$; black, both); Spearman $\rho$. **(D)** The 12 genes falling and 12 rising most with age in plasma B cells, with tonsils and adenoids tested together, and the plasma cell transcription factors PRDM1 (FDR $= 0.077$), XBP1 (FDR $= 0.73$) and IRF4 (FDR $= 0.66$). Columns are children ordered by age within each tissue, with expression (batch- and sex-adjusted) scaled per gene within each tissue. **(E)** The ten Hallmark and Reactome gene sets most associated with age in plasma B cells, with tonsils and adenoids tested together (camera), ordered by significance. Colour indicates direction (blue, lower with age; orange, higher with age); faded bars, FDR $\geq 0.05$; dashed line, FDR $= 0.05$.

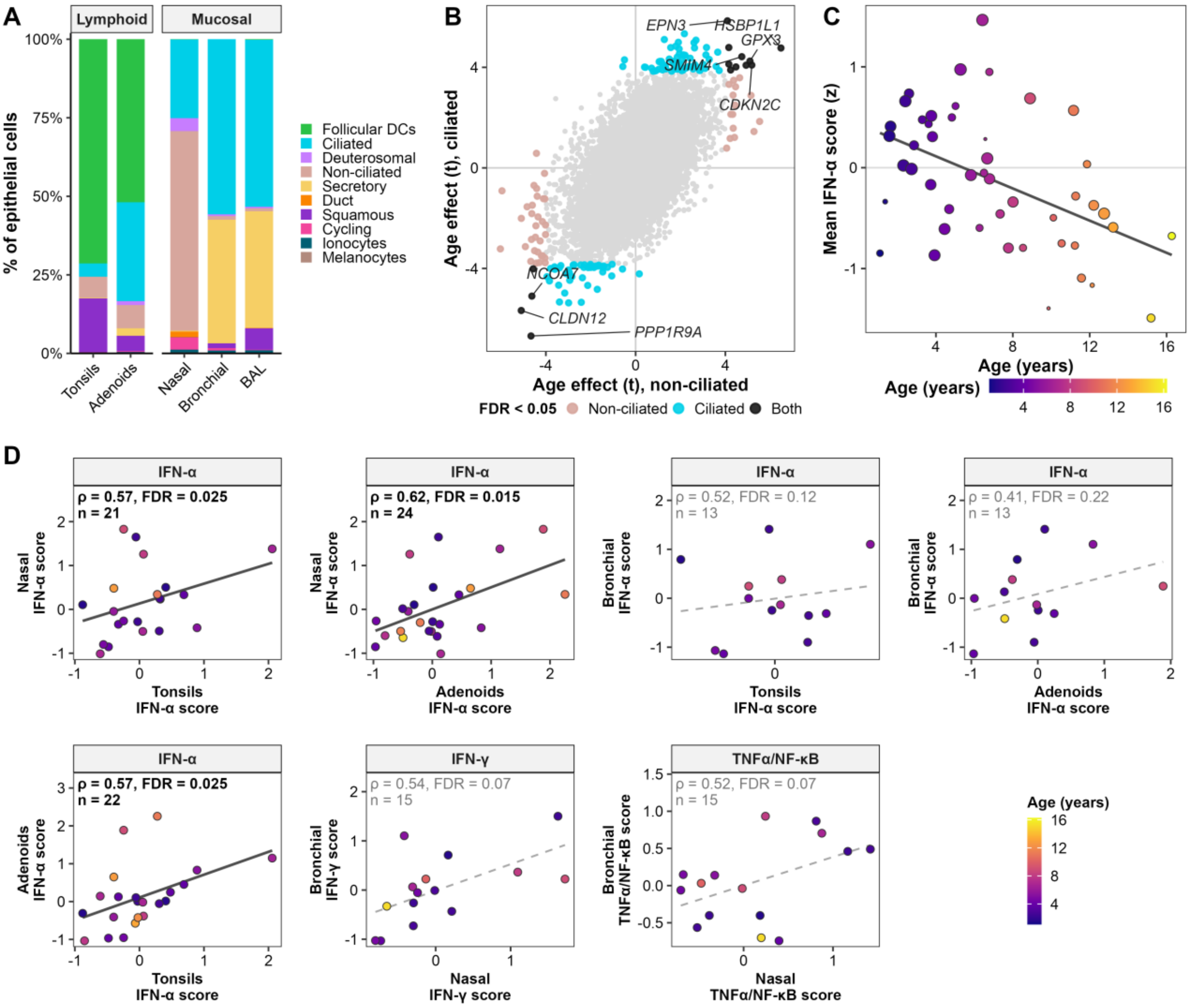


**Supplementary Figure 6.2. Epithelial composition and the IFN-α response per child.** **(A)** Epithelial lineage composition across tissues, shown as the percentage of epithelial cells belonging to each Level 2 subset. Tissues are grouped by compartment: lymphoid (tonsils, adenoids) and mucosal (nasal brushings, bronchial brushings, BAL). **(B)** Age effects for each gene in nasal non-ciliated (x) and ciliated (y) cells, coloured by where the gene changes with age (FDR $< 0.05$). **(C)** Mean IFN-α response score per child against age (mean over all populations of the batch- and sex-adjusted scores, as in Figure 7A). Each point represents an individual child, with point size indicating the number of populations; line, least-squares fit. **(D)** IFN-α response scores in paired samples for the five tissue pairs not shown in Figure 6F, and IFN-γ and TNFα/NF-κB scores in paired nasal and bronchial brushings. Each point represents an individual child, with batch and age effects removed for display. Partial Spearman $\rho$ (adjusted for age and batch) and FDR (IFN-α: over the six tissue pairs, as in Figure 6F; IFN-γ and TNFα/NF-κB: over the two programs); solid line, FDR $< 0.05$; dashed line, FDR $\geq 0.05$.

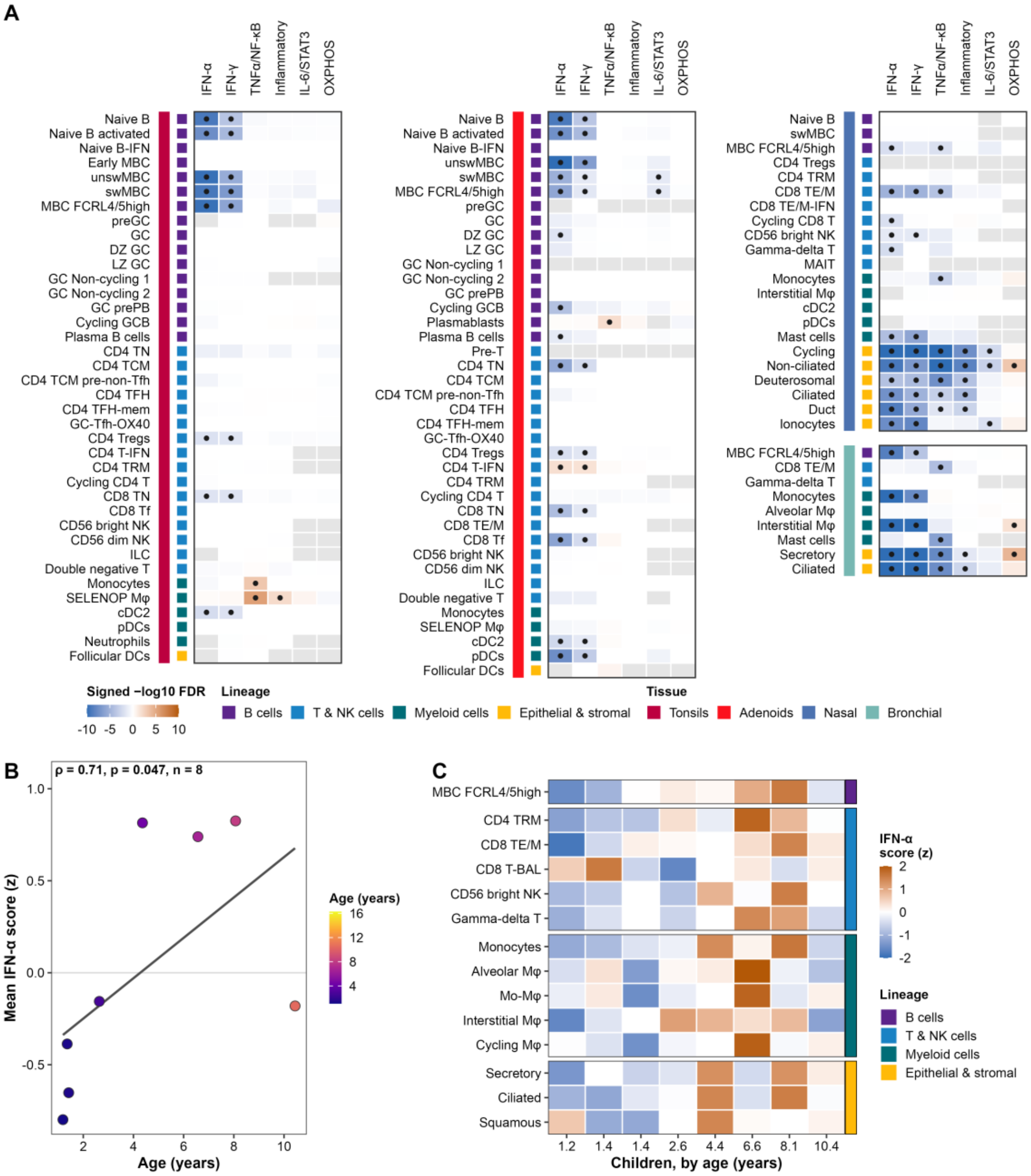


**Supplementary Figure 7.1. Six programs in every population, and the IFN-α response in BAL.** **(A)** Age-associated changes in six Hallmark programs (IFN-α response, IFN-γ response, TNFα signalling via NF-κB, inflammatory response, IL-6/JAK/STAT3 signalling and oxidative phosphorylation; camera) in every population with at least 12 children in tonsils, adenoids, nasal brushings and bronchial brushings. Bars indicate tissue and squares indicate lineage. Colour, signed −log10 FDR (blue, lower in older children; orange, higher); dot, FDR $< 0.05$; grey, not tested**.** **(B)** Mean IFN-α response score per child in BAL against age ($n = 8$), averaged over BAL populations. Each point represents an individual child; Spearman $\rho$ and p; solid line, $p < 0.05$. **(C)** IFN-α response score by BAL population (rows, grouped by lineage) and child (columns, ordered by age).
