## Supplementary Table 1 for "Single-cell profiling of five paediatric airway tissues reveals shared and tissue-specific immune programs that evolve from infancy to adolescence"

**Supplementary Table 1.** Participant metadata.

| | |
|---|---|
| **Demographics** | |
| - Sex (%female) | 44.4% |
| - Age (range) | 1.09-16.27 years |
| - Smoking or Vaping Exposure (%) | 31.5% |
| **Medical History** | |
| - Prematurity (%) | 11.1% |
| - Respiratory Related Admission in previous 12 months | 9.3% |
| - Doctor Diagnosed Asthma | 29.6% |
| - Doctor Diagnosed Allergic Rhinitis | 33.3% |
| - Doctor Diagnosed Protracted Bacterial Bronchitis | 5.5% |
| - Doctor Diagnosed Eczema | 29.6% |
| **Reason for Procedure** | |
| - Obstructive Sleep Apnoea | 66.7% |
| - Croup/Stridor | 11.1% |
| - Recurrent Tonsilitis | 7.4% |
| - Obstructive Sleep Apnoea & Recurrent Tonsillitis | 7.4% |
| - Hearing Issues | 5.5% |
| - Voice Concerns | 1.9% |
| **Medication Usage in Past Year** | |
| - Bronchodilator | 29.6% |
| - Inhaled Corticosteroid | 9.3% |
| - Oral Corticosteroid | 20.4% |
| - Intranasal Corticosteroid | 20.4% |
| **Respiratory Symptoms** | |
| - Cough in last 7 days | 18.5% |
| - Cough in last month | 38.9% |
| - Wheeze in last 7 days | 9.3% |
| - Wheeze in last month | 20.4% |
| - Respiratory Tract Infection in last month | 27.8% |
